# Working memory is intermittently represented in human neurons across tasks and brain regions

**DOI:** 10.64898/2026.12.23.776450

**Authors:** Zelin Yu, Mariam Ordyan, Bornali Kundu, Shuo Wang, Nuttida Rungratsameetaweemana

**Affiliations:** Department of Electrical Engineering, Columbia University, New York, NY 10027, USA; Institute for Neural Computation, University of California San Diego, La Jolla, CA 92093, USA; Department of Neurosurgery, University of Missouri, Columbia, MO 65211, USA; Department of Electrical Engineering and Computer Science, University of Missouri, Columbia, MO 65211, USA; Department of Radiology, Washington University in St. Louis, St. Louis, MO 63110, USA; Department of Biomedical Engineering, Columbia University, New York, NY 10027, USA

## Abstract

Working memory (WM) is thought to rely on persistent neuronal activity, but recent work in non-human primates suggests that WM information is expressed intermittently. Whether this reflects discrete network states or fluctuations of a persistent code is debated and has not been examined in humans. We analyzed over 2,600 human single neurons from three verbal and visual WM datasets. WM load could be decoded from medial temporal lobe populations during maintenance, but on single trials the read-out alternated between high and low decodability. These fluctuations exceeded those expected from a stationary code and were not accompanied by detectable changes in short-latency coupling. Where this could be tested, the read-out scaled with the number of memorized items, consistent with a graded load signal rather than discrete population states. Intermittent read-out extended to medial frontal neurons. Together, these findings suggest that intermittent WM expression in humans reflects fluctuations of a graded code.

## Introduction

Working memory (WM) enables the temporary maintenance and manipulation of information in the absence of external sensory input, supporting a broad range of cognitive functions including reasoning, decision-making, and goal-directed behavior [1, 2]. Classical theories propose that WM is supported by persistent neural activity, whereby stimulus-selective neurons continuously maintain task-relevant information throughout the maintenance periods [3–6]. Consistent with this view, persistent activity has been observed across multiple cortical and subcortical regions in diverse species and behavioral paradigms [7–10]. However, accumulating evidence suggests that WM representations may also be maintained in the absence of sustained firing [11–13]. In these activity-silent models, information is stored in transient changes in network state, such as short-term synaptic plasticity, and can be reactivated when behaviorally required [14–19]. Recent advances in large-scale neural recordings have demonstrated that population-level representations can remain stable despite substantial variability in the activity of individual neurons [20, 21]. Low-dimensional population dynamics, representational transformations, and transient coding states have been observed across cortical areas during WM, suggesting that neural representations evolve dynamically over time [22–26]. However, whether these dynamics reflect fluctuations in the expression of working-memory representations or distinct underlying network states remains poorly understood. Moreover, the circuit mechanisms accompanying these representational dynamics have yet to be established, particularly in the human brain.

The medial temporal lobe (MTL), comprising the hippocampus, entorhinal cortex, and amygdala, is traditionally associated with episodic memory [27], but is increasingly recognized as a contributor to WM [28–31]. In humans, single-neuron recordings have mostly been interpreted in terms of persistent activity. Specifically, neurons in the MTL and in the medial frontal cortex remain active during maintenance in a manner that depends on memory content and load [32–38], including for items that are currently unattended [39]. At the same time, analyses of spiking irregularity and of single-trial dynamics in such recordings point to bursty and transient firing of individual neurons [40, 41], and intracranial field potentials show bursts of gamma and beta activity during WM delays [42]. However, it is unknown whether the WM information carried by human neuronal populations is continuously available on single trials, or whether it is instead expressed intermittently.

Recently, large-scale recordings in the macaque lateral prefrontal cortex revealed that working-memory representations alternate between decodable (“On”) and non-decodable (“Off”) states during memory maintenance, suggesting that mnemonic representations are expressed intermittently rather than continuously [43]. A subsequent study in the macaque prefrontal and posterior parietal cortex also found that mnemonic information fluctuates within single trials, but concluded that delay activity persists across the population and that Off states reflect fluctuations in the fidelity of this activity [44]. Thus, it remains debated whether periods of low decodability constitute a distinct state of the network or reflect fluctuations of a code that is present throughout maintenance, and this question has not been addressed in the human brain.

Here, we address these questions in over 2,600 single neurons from three datasets in which patients performed verbal or visual WM tasks, and in which persistent activity during maintenance has been reported [32, 34, 35, 45, 46]. These datasets therefore allowed us to ask whether a load signal that is persistent on average is also continuously expressed on single trials. We first analyzed MTL populations in two datasets that differ in stimulus modality, and then tested whether the main findings generalize to a third dataset that includes neurons in the medial frontal cortex. We found that WM load could be decoded from population activity during maintenance, but that the single-trial read-out alternated between periods of high and low decodability and was more variable over time than expected from a stationary code, in pooled populations as well as on real trials within individual recording sessions. Importantly, in the visual WM dataset these periods were consistent with a graded load signal that fluctuates around the decision boundary of the read-out, and did not require a separate state of the population. A graded read-out was also found in the third dataset. Moreover, these periods were not accompanied by detectable changes in short-latency coupling between simultaneously recorded neurons, and the timing of spikes within single neurons was sufficient to produce the excess variability of the read-out. Together, our findings provide evidence from human neurons that a load signal that is reliably present on average is not continuously expressed on single trials, and they indicate that such intermittent read-out can arise from fluctuations of a graded code without switching between discrete network states. More broadly, these results suggest that intermittent expression of WM information on single trials may be a feature of WM maintenance that is shared across primate species and brain regions.

## Results

### Single-neuron recordings in the human medial temporal lobe during verbal working memory

We first analyzed single-neuron activity recorded from the human medial temporal lobe (MTL) during a verbal working memory (WM) task (Fig. 1A), in which persistent, load-dependent firing of hippocampal neurons has been reported [45]. On each trial, participants were presented with sets of 4, 6, or 8 letters, followed by a 3-s maintenance period. The probe letter was then presented and participants reported whether the probe was present or absent in the memorized set. For subsequent population analyses, set size 4 was defined as low load, whereas set sizes 6 and 8 were grouped as high load.

**Fig. 1.**
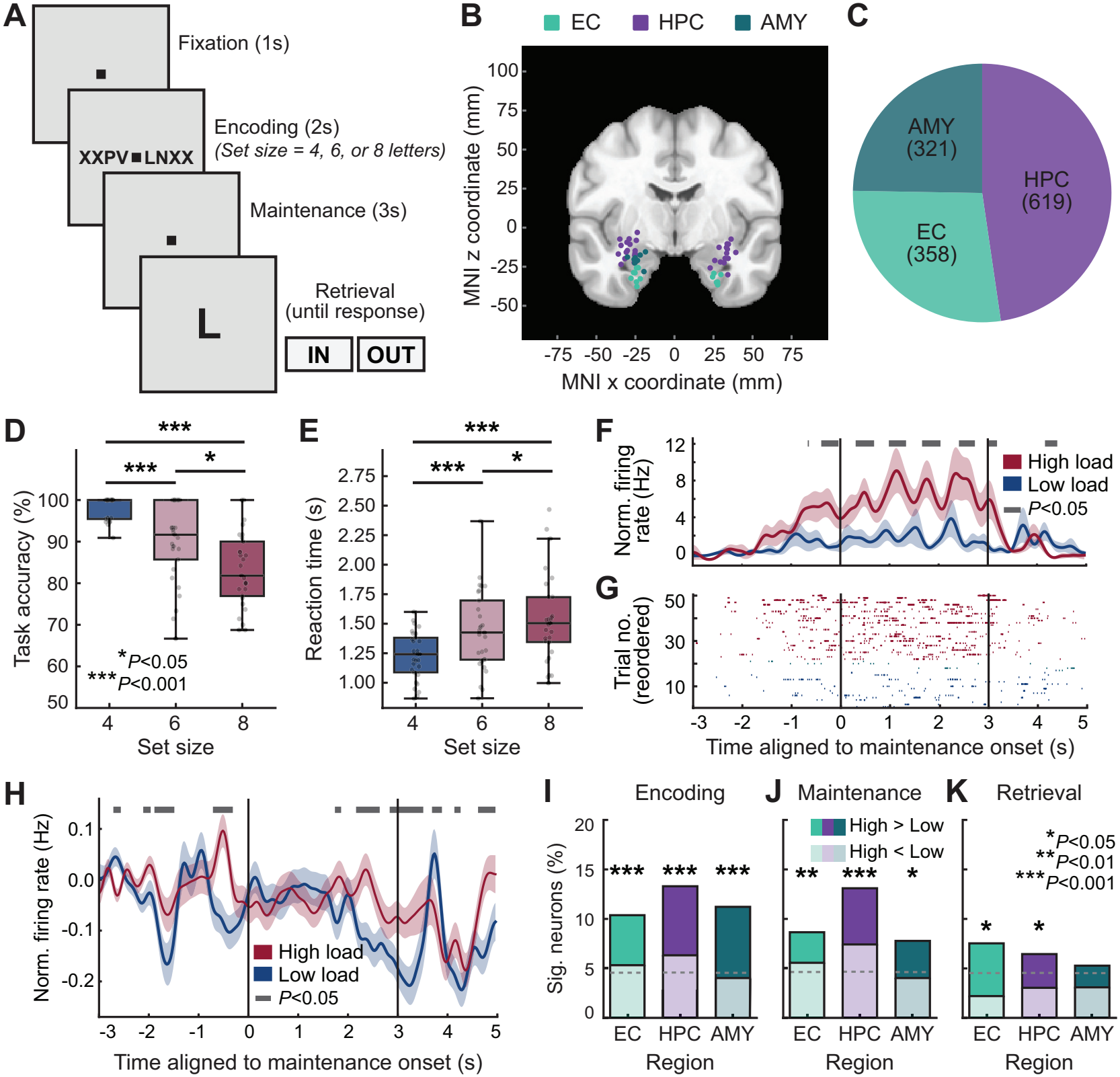
Single-neuron activity in the human MTL during verbal working memory. (A) A verbal working memory (WM) task. On each trial, the subject was presented with 4, 6 or 8 letters (low load: set size 4; high load: set size 6 & 8). Following a 3 s memory maintenance phase, a probe letter appeared and the subject needed to identify whether the probe letter was present (IN) or absent (OUT) in the memorized set. (B) Anatomical localization of recording sites. Electrode locations mapped to MNI152 standard space, color-coded by medial temporal lobe region: hippocampus (HPC), entorhinal cortex (EC), and amygdala (AMY). (C) Distribution of recorded neurons across HPC (n = 619), EC (n = 358), and AMY (n = 321) from 29 recording sessions in 9 patients (Table 1). (D) Task accuracy as a function of memory set size. Each dot denotes one session. (E) Reaction time (RT) for all trials by set size across participants. In (D) and (E), \**P* < 0.05, ***P < 0.001, paired Wilcoxon test, Holm-corrected. (F) An example hippocampal neuron’s peristimulus time histogram (PSTH) for high- and low-load trials, aligned to maintenance onset. Gray bars indicate time bins with significant differences between loads (permutation test, P < 0.05). Vertical lines mark maintenance onset and retrieval onset. (G) Raster plots for the same neuron as in (F). (H) Mean normalized firing of all neurons for high- and low-load trials. Shaded bands indicate *±* s.e.m. across neurons. Gray bars denote time windows with significant differences between high- and low-load trials (bootstrap test, P < 0.05; 1,000 resamples). (I–K) Proportion of neurons showing significant load-dependent modulation in EC, HPC, and AMY during (I) encoding, (J) maintenance, and (K) retrieval. Single-neuron load tuning was assessed using a Poisson generalized linear model (GLM), with significance determined by permutation of load labels across trials (10,000 permutations; α = 0.05, two-sided). Bar colors indicate the direction of load modulation (High > Low and High < Low). Dashed lines denote the mean fraction of tuned neurons expected under the region-specific permutation null distribution. *P < 0.05, **P < 0.01, ***P < 0.001, one-sided permutation test with Benjamini–Hochberg FDR correction.

Recordings were obtained from nine patients, with neurons distributed across the hippocampus (HPC), entorhinal cortex (EC), and amygdala (AMY) (Fig. 1B). After applying the firing-rate and trial-inclusion criteria used throughout the subsequent analyses, the dataset contained 1,298 neurons from 29 recording sessions, including 619 HPC, 358 EC and 321 AMY neurons (Fig. 1C).

Behavioral performance varied systematically with WM load. Across the 29 recording sessions, accuracy decreased significantly with increasing set size, with significant differences between set size 4 and 6 (P = 1.59 × 10^−4^, paired Wilcoxon test, Holm-corrected), 4 and 8 (*P* = 5.59 × 10^−8^), and 6 and 8 (Fig. 1D; *P* = 0.0168). Reaction times likewise increased with WM load, differing significantly between set sizes 4 and 6 (Fig. 1E; *P* = 4.23 × 10^−5^, paired Wilcoxon test, Holm-corrected), 4 and 8 (*P* = 1.19 × 10^−5^), and 6 and 8 (*P* = 0.0480). Together, these behavioral effects confirm that increasing memory load imposed progressively greater task demands.

We next examined firing activity across the task. Individual MTL neurons exhibited heterogeneous temporal response profiles, with some neurons showing transient increases in firing during portions of the maintenance period (Fig. 1F,G). However, these responses were not expressed as a uniform increase across the recorded population, and average firing rates across neurons did not significantly increase during maintenance (Fig. 1H). We therefore asked whether individual neurons nevertheless carried information about memory load. Subsets of neurons in HPC, EC and AMY showed significant load-dependent modulation during encoding and maintenance, and in HPC and EC during retrieval, with individual neurons exhibiting either increased or decreased firing at higher memory loads (Fig. 1I–K). During maintenance, significant load-dependent modulation was observed in 8.66% of EC neurons (*P* = 2.63 × 10*^−^*^3^, one-sided permutation test, FDR corrected), 13.09% of HPC neurons (*P* = 2.99 × 10*^−^*^4^), and 7.79% of AMY neurons (*P* = 0.014). Individual load-modulated neurons exhibited both increased and decreased firing at higher memory loads, indicating that WM load modulated the activity of subsets of neurons across MTL despite the absence of a uniform population-wide increase in firing rate.

### Temporally structured population representations during verbal WM

To determine whether the distributed load-dependent activity observed across individual neurons supported a population-level representation of WM load, we trained a linear support vector machine (SVM) to discriminate low- from high-load trials using MTL population firing rates within successive time windows across the trial. During maintenance, decoding accuracy reached 63.60%, significantly exceeding the permutation-derived null accuracy of 50.04% (Fig. 2A; *P* = 9.99 × 10^−4^, one-sided empirical permutation test, 1,000 permutations). Significant decoding was also observed during encoding (71.03%; *P* = 9.99 × 10^−4^) and retrieval (61.98%; *P* = 0.0040). Thus, MTL population activity contained information about WM load even in the absence of a uniform increase in average population firing rate. Decoding performance during encoding and maintenance did not depend on the particular trials sampled for the pseudo-population (Supplementary Fig. 1). Retrieval-period decoding was weaker and more variable across trial draws, exceeding the shuffled null in 15 of 30 draws.

**Fig. 2.**
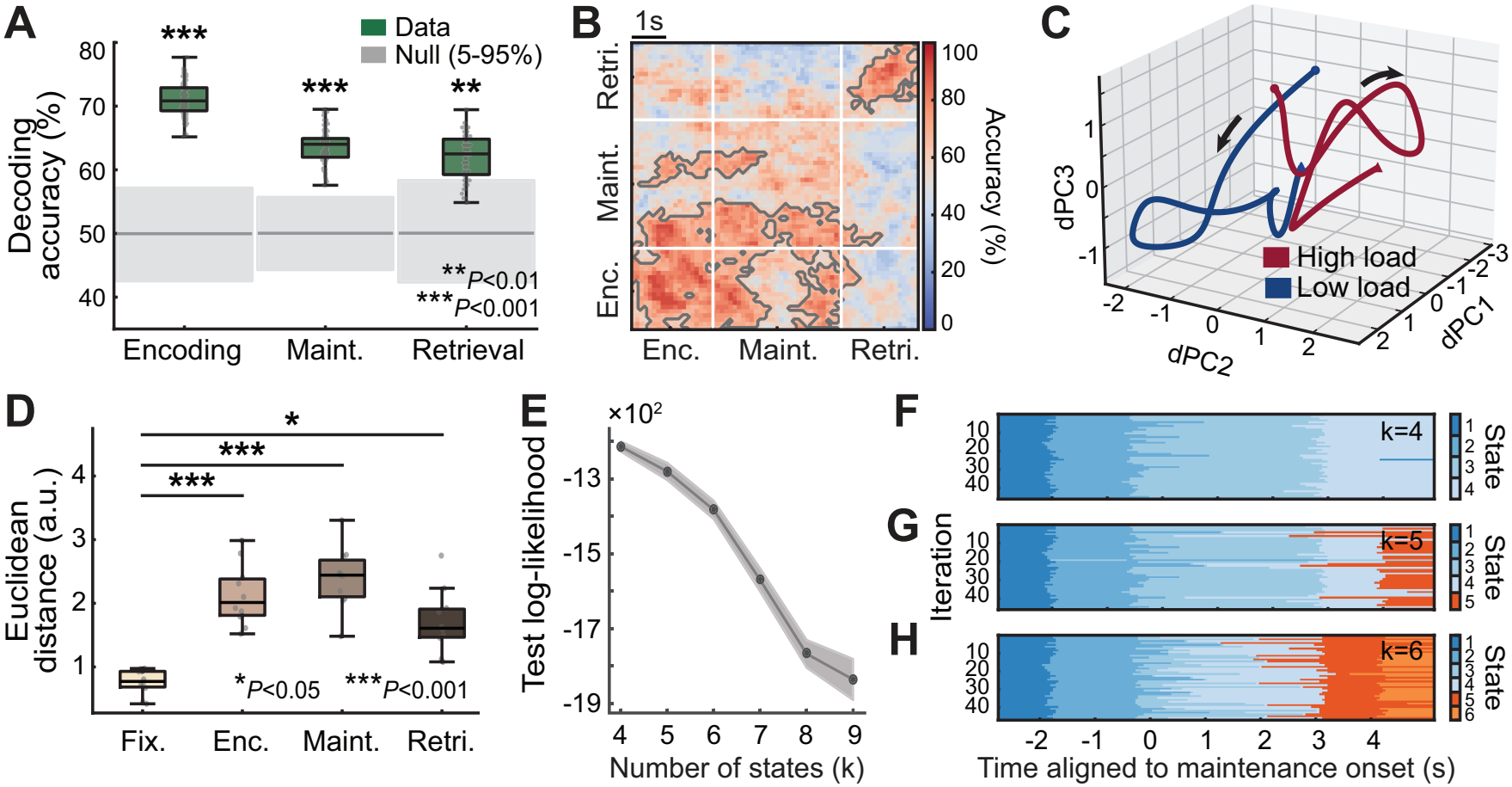
Population representations of WM load during verbal working memory. (A) Population decoding accuracy for WM load during encoding, maintenance, and retrieval. Decoding performance for the observed data (green) was compared with a label-shuffled null distribution (gray). \*\**P* < 0.01, \*\*\**P* < 0.001, one-sided empirical permutation test, 1,000 permutations. (B) Cross-temporal decoding of WM load. A linear SVM with leave-one-out cross-validation (LOOCV) was trained and tested on normalized firing rates computed in 200 ms windows stepped every 100 ms. The vertical and horizontal axes represent training and testing windows, respectively. Color indicates decoding accuracy for classifiers trained at one time bin and tested at another. Gray contours indicate clusters with significant above-chance decoding (*P* < 0.05, cluster-based permutation test). Cluster sizes expected under the null were estimated from 1,000 label-shuffled iterations. (C) Demixed principal component analysis (dPCA) trained on population activity from training trials and evaluated on held-out test trials. Trajectories for low- and high-load conditions are shown across all task phases in the first three demixed components. Circles mark fixation onset and triangles mark retrieval end. (D) Pairwise Euclidean distance between high- and low-load population trajectories during fixation, encoding, maintenance, and retrieval. \**P* < 0.05, \*\*\**P* < 0.001, Kruskal–Wallis test with post hoc Dunn’s multiple comparisons. (E) Log-likelihood evaluated on the testing-half trajectory as a function of the number of hidden states (k) in the hidden Markov model (HMM). Points indicate mean log likelihood, and shading indicates *±* s.e.m. across valid trial splits. (F–H) Inferred HMM state sequences across repeated model fits for (F) k = 4, (G) k = 5, and (H) k = 6. Each row represents an independent model-fitting iteration, and colors denote inferred latent states. Time is aligned to maintenance onset.

The temporal stability of the population representation of WM load throughout the 3-s maintenance period was assessed using leave-one-out (LOO) cross-temporal decoding. For each held-out trial, a linear SVM was trained on population activity at one time bin and tested on the held-out trial across all other time bins, allowing us to assess whether the load representation generalized across time. Cross-temporal decoding showed only partial generalization between different maintenance bins (Fig. 2B). Decoders trained in approximately the first second of maintenance generalized to windows throughout the maintenance period, whereas decoders trained later generalized only to encoding and early maintenance windows or did not yield significant decoding. Thus, the population pattern that carried load information early in maintenance remained informative throughout maintenance, whereas decoders trained on later windows generalized less.

The partial cross-temporal generalization suggested that the expression of WM load was not uniform across the maintenance period. Demixed principal component analysis (dPCA) provided complementary evidence for this temporal organization by characterizing the low-dimensional structure of population activity across the trial [47]. Population trajectories evolved over time while maintaining separable low- and high-load activity patterns (Fig. 2C). To quantify this separation, we measured the Euclidean distance between the low- and high-load population trajectories across task phases. Population separation differed significantly across phases (Fig. 2D; H(3) = 26.33, *P* = 8.14 *×* 10^−6^, Kruskal–Wallis test). Relative to fixation, the distance between low- and high-load trajectories was significantly greater during encoding (*P* = 3.54 *×* 10^−4^, Dunn’s post hoc test, Bonferroni-corrected), maintenance (*P* = 1.15 *×* 10^−5^), and retrieval (*P* = 0.042). In contrast, distances did not differ significantly among encoding, maintenance, and retrieval (all Bonferroni-corrected *P* > 0.23). These results further support a temporally evolving yet load-separable organization of MTL population activity throughout the task.

Given this prominent temporal structure, we next asked whether the organization of population activity could be recovered without providing the model with information about the experimenter-defined task phases. We applied an unsupervised hidden Markov model (HMM) to the low-dimensional population trajectories and systematically varied the number of latent states from k = 2 to k = 9. A solution was considered valid only if the duration of its first inferred state was compatible with the fixation period (see *Methods*). No model with k = 2 or k = 3 states met this criterion in any of the 100 train–test splits (Supplementary Fig. 2A), such that at least four states were required. Importantly, the test-trajectory log-likelihood decreased monotonically from k = 4 to k = 9 (Fig. 2E), indicating that models with additional states did not provide a better account of held-out data. We therefore treated the segmentations obtained for k = 4 to k = 6 (Fig. 2F–H) as descriptive.

To determine whether the inferred states reflected the temporal organization of the task, we compared state boundaries with experimentally defined task transitions (Fig. 2F–H). With k = 4, the inferred state boundaries closely approximated the four major task phases (fixation, encoding, maintenance, and retrieval), despite the HMM receiving no explicit information about their timing (Fig. 2F). This correspondence indicated that the dominant temporal organization of MTL population activity could be recovered directly from the neural dynamics. Critically, when the number of states was increased to k = 5, an additional temporal subdivision emerged primarily during retrieval, at approximately 4 s (Fig. 2G). Notably, with k = 6, a further subdivision emerged within the maintenance phase itself (Fig. 2H), revealing temporal heterogeneity within an otherwise experimentally homogeneous interval. The segmentations obtained for k = 7 and k = 8 and the durations of the inferred states for k = 4 to k = 8 are shown in Supplementary Fig. 2B–H.

Because these population trajectories were constructed from trial-averaged activity, they do not establish whether WM load representations fluctuate within individual trials. We therefore examined the temporal dynamics of single-trial decoding.

### WM representations are expressed intermittently within individual trials during maintenance

Given the temporal heterogeneity observed during maintenance, we performed time-resolved LOO decoding using a linear SVM to characterize the expression of WM load within individual trials. For each held-out trial, the decoder was trained to discriminate low- from high-load conditions using the remaining trials, and decoding confidence for the true load condition was evaluated across successive time windows of the held-out trial. This approach provided a trial-by-trial measure of the strength with which WM load information was expressed in the population activity over time.

Despite above-chance decoding at the population level, individual trials exhibited pronounced temporal fluctuations in decoding confidence during maintenance, with periods of high decoding confidence interspersed with periods of weak or undetectable load-related information (Fig. 3A). To characterize the temporal expression of these representations, we identified periods in which decoding confidence significantly exceeded the label-shuffled null distribution (*P* < 0.05, termed ON periods) and periods in which decoding confidence did not substantially exceed the null distribution (*P* > 0.20, termed OFF periods; one-sided empirical permutation test, 100 permutations). The resulting trial-wise coding patterns revealed intermittent ON periods separated by OFF periods of variable duration across individual trials (Fig. 3B), suggesting that the expression of WM representations was not uniform throughout maintenance. Specifically, 9.5% of the 50-ms windows of the maintenance period were labeled as ON and 75.7% as OFF (see *Methods*), and each of the 24 pseudo-trials contained both ON and OFF periods.

**Fig. 3.**
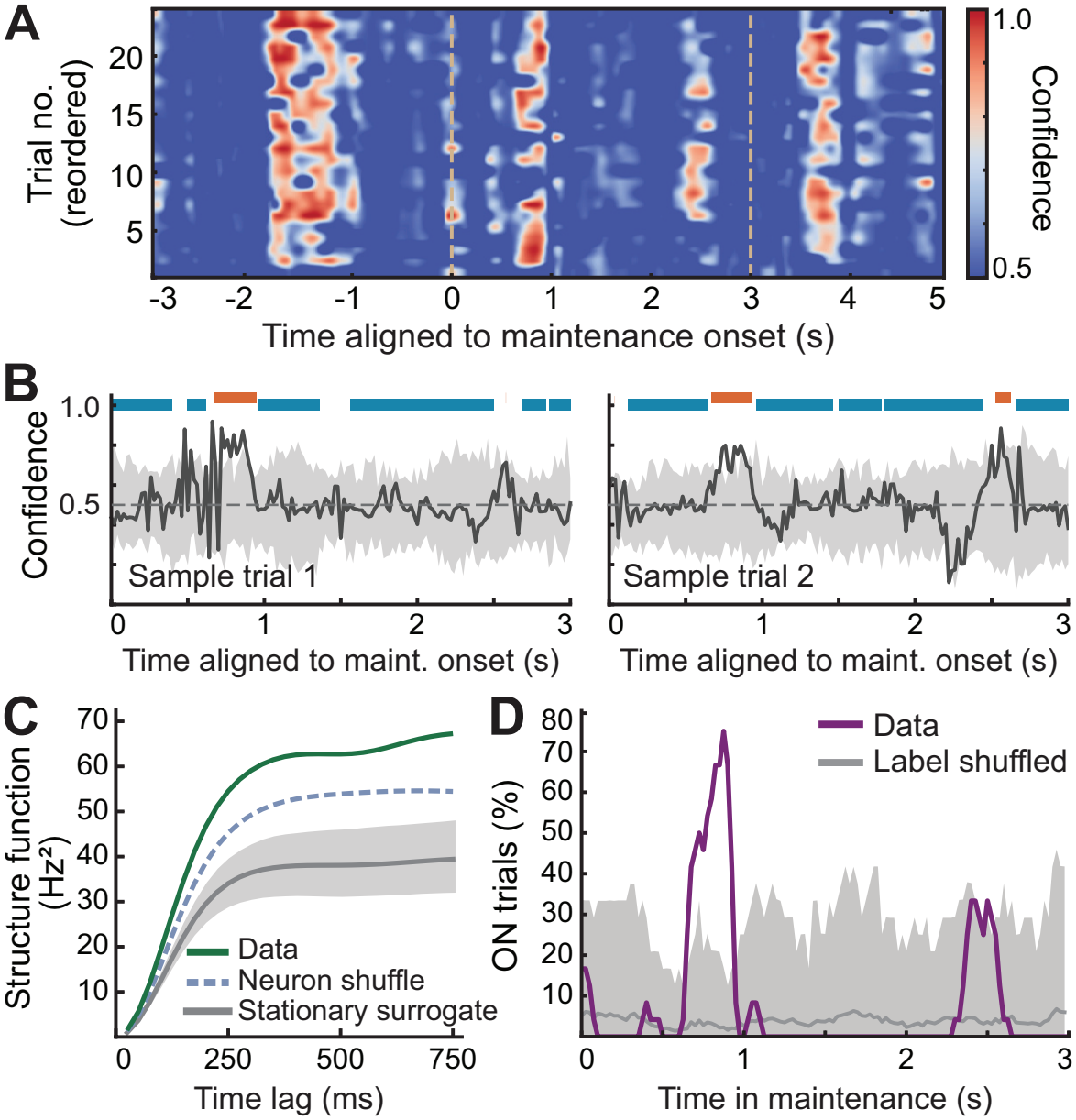
Intermittent expression of WM load within single trials in the verbal WM dataset. (A) Trial-wise decoding confidence across the task. Trials are reordered by load, with the top 12 rows corresponding to high load and the remaining 12 rows to low load. Color indicates the decoder confidence assigned to the correct load. Time is aligned to maintenance onset; dashed vertical lines mark task-phase boundaries. (B) Example single-trial fluctuations in decoding confidence during maintenance for a low-load trial (left; Sample trial 1) and a high-load trial (right; Sample trial 2). Dark gray traces indicate decoding confidence, and gray shading denotes the null distribution obtained from 100 label shuffles. Colored bars indicate the labels defined relative to the null distribution: ON windows (orange) correspond to significantly decodable periods (*P* < 0.05), whereas OFF windows (blue) correspond to non-decodable periods (*P* > 0.20). (C) Structure function of the read-out of held-out trials, that is, the mean squared change of the read-out between two windows of the same trial as a function of the time between them. The real data (green) were compared with stationary surrogates (gray), in which each trial retains its spike count and each time bin retains its spike count for every neuron. The gray line and shading show the mean and the 2.5th to 97.5th percentile of the 100 surrogates of a split. The dashed line shows surrogates in which every neuron has its own trial order (neuron shuffle). Curves and shading are averages over 20 random splits of the trials. (D) Percentage of trials labeled ON in each window of the maintenance period (purple). The gray line and shading show the mean and the 2.5th to 97.5th percentile of 120 maps in which the whole decoding was repeated with shuffled load labels. ON windows were labeled with the same rule in the real and the shuffled maps (*P* < 0.05 against the label-shuffle null distribution, pooled over trials in each window).

To determine whether these fluctuations exceeded what is expected from a stationary code, in which the load signal is equally present throughout the maintenance period and the read-out varies over time only because spiking is variable, we generated surrogate trials in which, for each neuron, the spikes of the maintenance period were redistributed across the trials of the same set size, such that each trial retained its spike count and each 25-ms bin retained its spike count across trials. These surrogates therefore preserved the average time course of each neuron and its trial-to-trial differences in firing rate, and removed only the timing of the spikes within a trial. Importantly, the decoders were trained on one half of the real trials and were applied, without retraining, to the held-out real trials and to surrogates of the same held-out trials, so that the real and the surrogate read-outs were obtained with the same decoder (see *Methods*). The read-out of a held-out trial in a given window was defined as the signed distance of its population firing-rate vector from the decision boundary of the decoder (in Hz), such that the variance of the read-out over time within a trial is expressed in Hz^2^. This variance was 29.8 Hz^2^ in the real data compared to 17.5 Hz^2^ in the surrogates, and the real value exceeded all 100 surrogates in 20 of 20 random splits of the trials (*P* = 0.020). Thus, the variance of the read-out over time was 1.7 times that expected from a stationary code. Consistent with this, the structure function of the read-out, that is, the mean squared change of the read-out between two time points of a trial as a function of their separation, was larger in the real data than in the surrogates (Fig. 3C). The same result was obtained when every neuron was scaled to unit variance before decoding and when a single decoder was used for the whole maintenance period (see *Methods*). Moreover, surrogates in which each neuron retained its own time course within a trial, but in which the trials of different neurons were no longer matched, remained more variable than the stationary surrogates (their mean exceeded all stationary surrogates in 20 of 20 splits), indicating that the timing of the spikes within single neurons was sufficient to produce the effect. Together, these results show that the single-trial read-out of WM load in the MTL was more variable over time than expected from a stationary code.

To test whether these fluctuations reflected transitions between two discrete population states, we fit HMMs with either one or two latent states to the decoding confidence during the maintenance period (Supplementary Fig. 3A,B). The two-state model yielded a lower Bayesian information criterion (BIC) than the one-state model across resampled pseudo-populations (Supplementary Fig. 3C). Importantly, however, the two-state model was likewise preferred for all 60 control maps in which the whole decoding analysis was repeated with shuffled load labels, and which therefore contained no load information (Supplementary Fig. 3F). Thus, this model comparison did not distinguish a population with two states from a population without them, and we therefore use ON and OFF only to denote periods of high and low decodability.

To assess whether the timing of ON periods was partially aligned across trials, we quantified the proportion of trials classified as ON at each time window during maintenance and compared it with the corresponding null distribution obtained from label-shuffled data (Fig. 3D). Specifically, the whole decoding analysis was repeated 120 times with shuffled load labels, and ON windows were labeled with the same rule in the real and the shuffled-label maps (see *Methods*). The proportion of ON trials exceeded chance expectations, with pronounced temporal alignment across trials approximately 0.7–1.0 s after maintenance onset. It peaked at 75.0% (18 of 24 pseudo-trials) in the window starting 0.875 s after maintenance onset, a value that was not reached in any window of the 120 shuffled-label maps (*P* = 0.008), and exceeded the 97.5th percentile of the shuffled-label maps in 12 consecutive windows between 0.65 and 0.975 s. In contrast, no trial was ON in 79 of the 120 windows. A second, smaller increase between 2.3 and 2.7 s after maintenance onset (33.3% of the trials) exceeded this percentile in only 2 windows and was therefore not interpreted. These results suggest that the intermittent expression of WM representations exhibited a shared temporal organization across individual trials during verbal WM. Because each pseudo-trial combines trials from different sessions, such an alignment across pseudo-trials reflects a component of the load signal that is time-locked to the task. Importantly, this component does not account for the excess variability of the read-out reported above, because the stationary surrogates retained the average time course of each neuron and the mean time course across trials was subtracted from the read-out before its variance was computed (see *Methods*).

Together, these results suggest that the expression of verbal WM representations in the human MTL was intermittent rather than uniform throughout maintenance. Within individual trials, periods of reliable WM load read-out (ON) were interspersed with periods of weaker decoding confidence (OFF), despite unchanged external task demands.

### WM load representations generalize to visual WM

To determine whether the load-dependent population dynamics observed during verbal WM generalized across stimulus modalities and task structures, we analyzed an independent dataset of single-neuron activity recorded from the human MTL during a visual WM task (Fig. 4A), in which persistent firing of MTL neurons during maintenance has likewise been reported [35]. On each trial, participants were presented with a visual array containing 1, 2, 4, or 6 colored squares that had to be encoded and retained in WM. Following 0.8-s stimulus presentation, the squares disappeared and participants maintained the visual information across a 0.9-s maintenance period, followed by a retrieval period in which participants reported whether the new array was same (SAME) or different (DIFF) from the memorized array. Thus, unlike the verbal WM task, which required maintenance of letter sets across a 3-s delay, the visual WM task required maintenance of visually presented information over a substantially shorter interval. Memory demand was manipulated parametrically by varying the number of items presented on each trial. For subsequent analyses, set sizes 1 and 2 were grouped as low load, whereas set sizes 4 and 6 were grouped as high load. After applying the trial-inclusion and firing-rate criteria (see *Methods*), the dataset contained 607 neurons from 15 recording sessions in 12 patients, including 344 HPC, 166 EC, and 97 AMY neurons (Fig. 4B,C).

**Fig. 4.**
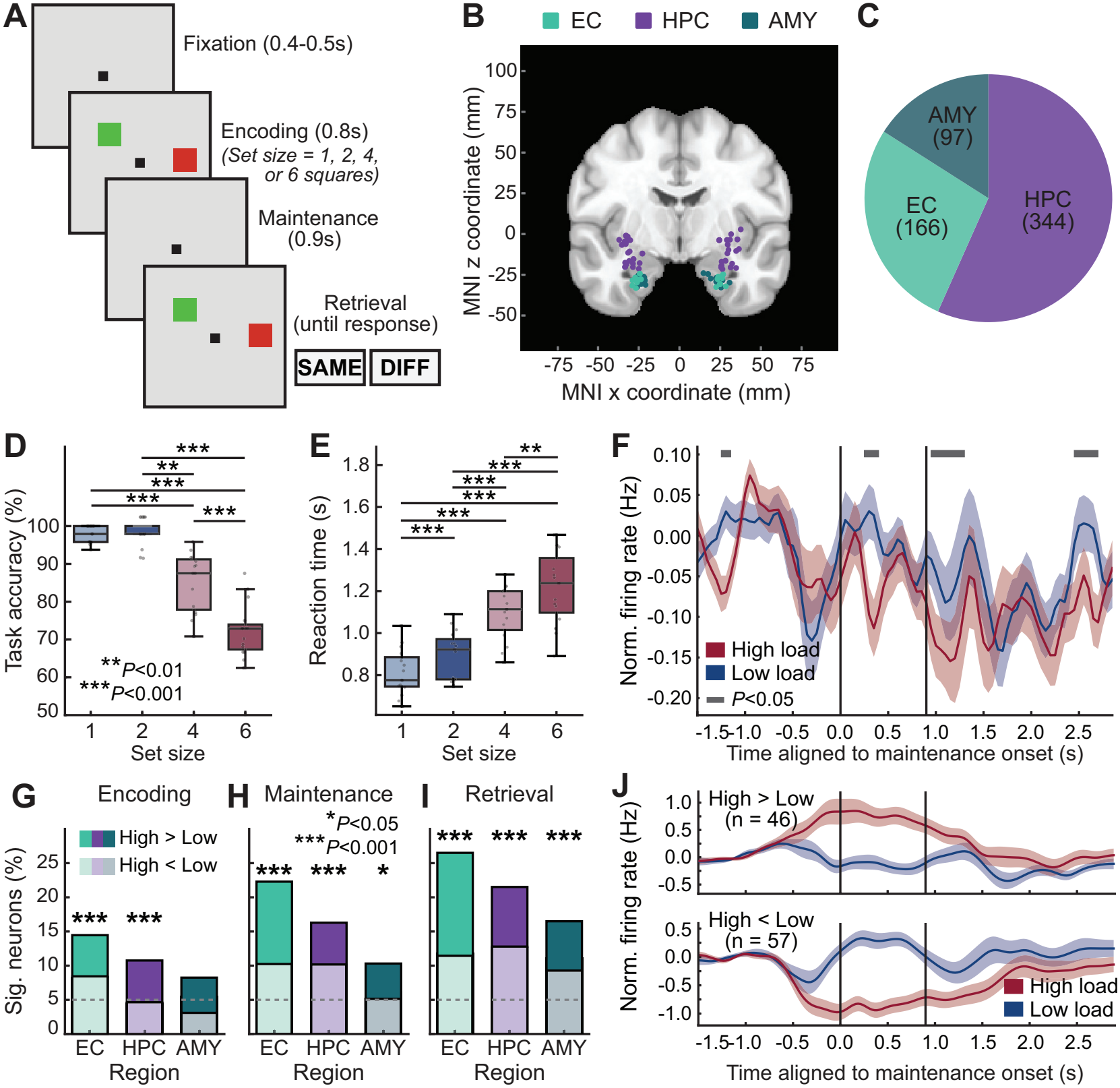
Single-neuron activity in the human MTL during visual working memory. (A) A visual working memory (WM) task. On each trial, the subject was presented with 1, 2, 4 or 6 colored squares (low load: set size 1 & 2; high load: set size 4 & 6). Following a 0.9 s memory maintenance phase, a set of colored squares appeared and the subject needed to identify whether the set was same (SAME) or different (DIFF) from the memorized set. (B) Anatomical localization of recording sites. Electrode locations mapped to MNI152 standard space, color-coded by medial temporal lobe region: hippocampus (HPC), entorhinal cortex (EC), and amygdala (AMY). (C) Distribution of recorded neurons across HPC (n = 344), EC (n = 166), and AMY (n = 97) from 15 recording sessions in 12 patients (Table 2). (D) Task accuracy as a function of memory set size. Each dot denotes one session. (E) Reaction time (RT) for all trials by set size across patients. In (D) and (E), \*\**P* < 0.01, \*\*\**P* < 0.001, paired Wilcoxon test, Holm-corrected. (F) Mean normalized firing of all neurons for high- and low-load trials. Shaded bands indicate *±* s.e.m. across neurons. Gray bars denote time windows with significant differences between high- and low-load trials (bootstrap test, *P* < 0.05; 1,000 resamples). (G–I) Proportion of neurons showing significant load-dependent modulation in EC, HPC, and AMY during (G) encoding, (H) maintenance, and (I) retrieval. Single-neuron load tuning was assessed using a Poisson generalized linear model (GLM) that included the load of the preceding trial as a covariate (Methods), with significance determined by permutation of current-load labels within preceding-load groups (10,000 permutations; α = 0.05, two-sided). Bar colors indicate the direction of load modulation (High > Low and High < Low). Dashed lines denote the mean fraction of tuned neurons expected under the region-specific permutation null distribution. \**P* < 0.05, \*\*\**P* < 0.001, one-sided permutation test with Benjamini–Hochberg FDR correction. (J) Mean normalized firing rates during high- and low-load trials for neurons exhibiting significant positive (top, n = 46) or negative (bottom, n = 57) load modulation during maintenance. Shaded bands indicate *±* s.e.m. across neurons. Vertical black lines indicate the onset of maintenance and retrieval.

Behavioral performance varied systematically with memory load (Fig. 4D,E). Across the 15 recording sessions, accuracy decreased from 97.9% to 97.8%, 83.9%, and 72.9%, while mean reaction time increased from 0.81 to 0.90, 1.11, and 1.22 s for set sizes 1, 2, 4, and 6, respectively. All pairwise differences were significant (P ≤ 0.0034, paired Wilcoxon test, Holm-corrected), except for accuracy between set sizes 1 and 2 (*P* = 0.76). As in verbal WM, individual neurons exhibited heterogeneous response profiles and load-dependent modulation (Supplementary Fig. 9A), without a uniform increase in population firing with memory load (Fig. 4F).

We therefore quantified load-dependent modulation at the single-neuron level using a Poisson generalized linear model (GLM), including preceding-trial load as a covariate to account for the temporal structure of the memory-load sequence. Significant current-load modulation was observed in subsets of neurons across HPC, EC, and AMY during task periods, with 8.25–26.51% of neurons exhibiting significant load tuning across regions and task phases (Fig. 4G–I; all *P* < 0.001, except AMY during encoding, *P* = 0.110, and AMY during maintenance, *P* = 0.027, one-sided permutation test, FDR corrected). Neurons exhibiting significant load tuning during maintenance included both high-load-preferring (n = 46) and low-load-preferring (n = 57) neurons, with load-dependent firing-rate differences emerging during encoding and persisting throughout maintenance (Fig. 4J).

We examined whether these heterogeneous single-neuron responses collectively encode memory load at the population level. Population decoding reliably discriminated low- from high-load trials across the task and was strongest during maintenance, reaching 82.99% accuracy and significantly exceeding the permutation-derived null accuracy of 49.94% (Fig. 5A; *P* = 9.99 *×* 10^−4^, one-sided empirical permutation test), indicating particularly robust representations of memory load during maintenance. Cross-temporal decoding revealed strong generalization across much of the 0.9-s maintenance interval (Fig. 5B), in contrast to the more limited temporal generalization observed during the 3-s maintenance period of verbal WM. This broader cross-temporal generalization indicates that the population representation was comparatively stable over the shorter maintenance period.

**Fig. 5.**
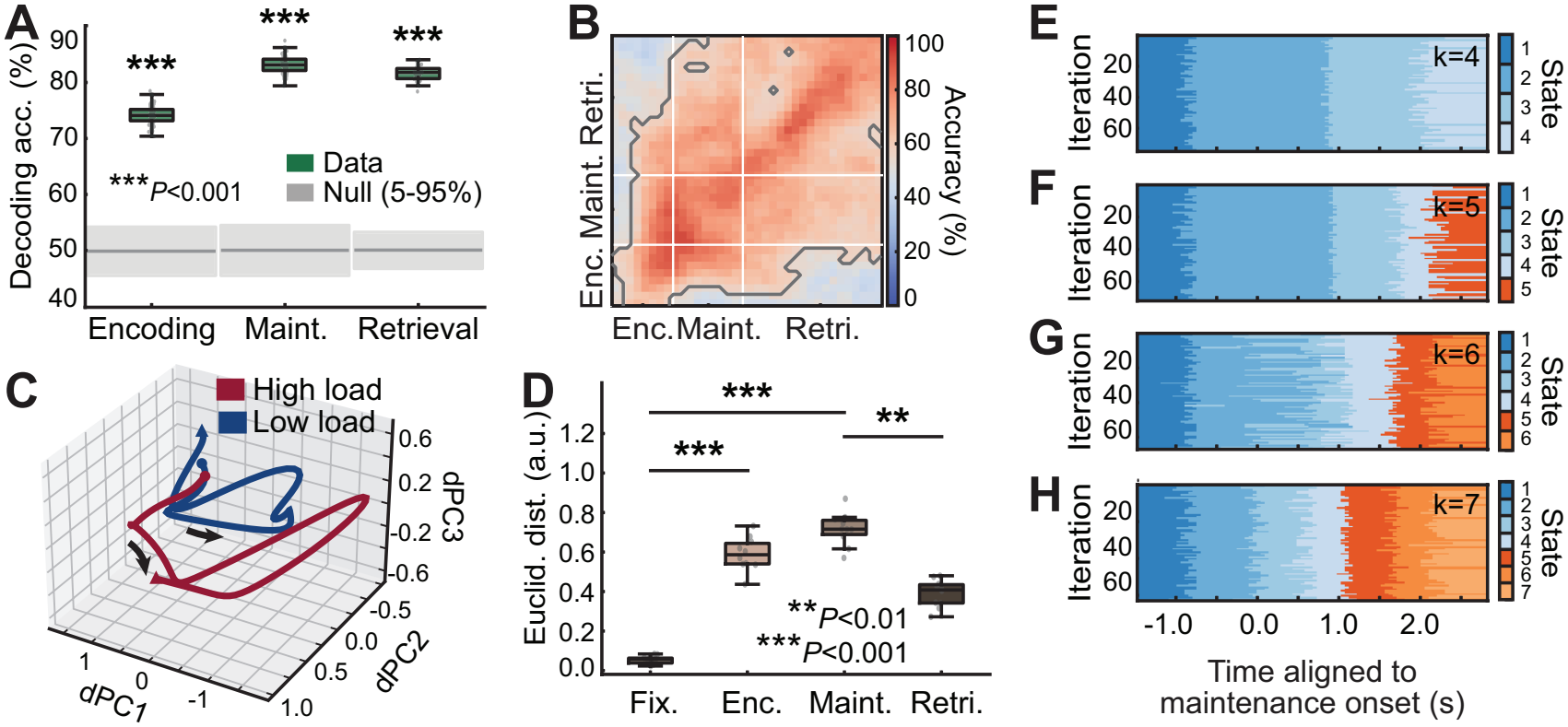
Population representations of WM load during visual working memory. (A) Population decoding accuracy for WM load during encoding, maintenance, and retrieval. Decoding performance for the observed data (green) was compared with a label-shuffled null distribution (gray). \*\*\**P* < 0.001, one-sided empirical permutation test, 1,000 permutations. (B) Cross-temporal decoding of WM load. A linear SVM with leave-one-out cross-validation (LOOCV) was trained and tested on normalized firing rates computed in 200 ms windows stepped every 100 ms. The vertical and horizontal axes represent training and testing windows, respectively. Color indicates decoding accuracy for classifiers trained at one time bin and tested at another. Gray contours indicate clusters with significant above-chance decoding (*P* < 0.05, cluster-based permutation test). Cluster sizes expected under the null were estimated from 1,000 label-shuffled iterations. (C) Demixed principal component analysis (dPCA) trained on population activity from training trials and evaluated on held-out test trials. Trajectories for low- and high-load conditions are shown across all task phases in the first three demixed components. Circles mark fixation onset and triangles mark retrieval end. (D) Pairwise Euclidean distance between high- and low-load population trajectories during fixation, encoding, maintenance, and retrieval. \*\**P* < 0.01, \*\*\**P* < 0.001, Kruskal-Wallis test with post hoc Dunn’s multiple comparisons test. (E–H) Inferred HMM state sequences across repeated model fits for (E) k = 4, (F) k = 5, (G) k = 6, and (H) k = 7. Each row represents an independent model-fitting iteration, and colors denote inferred latent states. Time is aligned to maintenance onset.

dPCA further revealed temporally evolving population trajectories that remained separated between low- and high-load conditions (Fig. 5C). This separation is quantified by measuring the Euclidean distance between the low- and high-load trajectories across task phases. Representational separation differed significantly across phases (Fig. 5D; H(3) = 34.45, *P* = 1.59 *×* 10^−7^, Kruskal–Wallis test), with significant differences between fixation and encoding (*P* = 3.54 *×* 10^−4^, Dunn’s post hoc test, Bonferroni-corrected), fixation and maintenance (*P* = 2.42 *×* 10^−7^), and maintenance and retrieval (*P* = 0.0026). This provides complementary evidence that memory load was represented in the geometry of population activity rather than solely in the performance of the supervised decoder.

To characterize the temporal organization of population activity without imposing experimenter-defined task boundaries, we applied an unsupervised HMM with systematically increasing numbers of latent states to the population activity (Fig. 5E–H). At k = 4 and k = 5, additional state separation emerged primarily during retrieval, whereas the encoding and maintenance remained largely represented by a common latent state (Fig. 5E,F). Beginning at k = 6, an additional temporal subdivision emerged within maintenance (Fig. 5G), which became more pronounced at k = 7 (Fig. 5H). As in the verbal WM dataset, no valid solution was found for k = 2 or k = 3 (Supplementary Fig. 9B). In contrast to the verbal WM dataset, however, the test-trajectory log-likelihood did not decrease monotonically with k and was highest for k = 7 (Supplementary Fig. 9C). The segmentation obtained for k = 8 is shown in Supplementary Fig. 9D. Thus, as in the verbal WM dataset, increasing the resolution of the latent-state model revealed additional temporal structure within maintenance that was not explicitly defined by the task. These findings suggest that visual WM population activity exhibited temporal heterogeneity despite the comparatively strong temporal generalization of the load representation across the shorter maintenance interval.

Together, these analyses demonstrate that heterogeneous single-neuron load modulation, decodable population representations of memory load, and additional temporal structure within maintenance generalized from verbal to visual WM, while also revealing differences in the temporal stability of the population code across task designs.

### Intermittent expression and graded representation of visual WM load

To determine whether the intermittent expression of WM representations generalized across stimulus modalities, we applied the same trial-wise decoding framework to the visual WM dataset. Given the stronger cross-temporal generalization observed during visual WM maintenance, this analysis further allowed us to assess whether temporal stability at the population level was accompanied by uniform expression of WM information within individual trials.

Despite the stronger cross-temporal generalization observed at the population level, decoding confidence exhibited substantial temporal fluctuations within individual trials, with periods of high decoding confidence interspersed with periods of weaker decoding confidence (Fig. 6A). Using the same surrogate analysis as in verbal WM, we found that the temporal variance of the population read-out exceeded that expected from stationary surrogates (15.1 compared to 12.9 Hz^2^), with the real value exceeding all 100 surrogates in 28 of 32 random splits (*P* = 0.020). Consistent with this observation, the structure function of the population read-out was larger in the real data than in the stationary surrogates (Fig. 6B). Moreover, surrogates in which each neuron retained its own time course within a trial, but in which the trials of different neurons were no longer matched, yielded a variance close to that of the real data (14.7 compared to 15.1 Hz^2^), with their mean exceeding all stationary surrogates in 23 of 32 splits. This indicates that, as in the verbal WM dataset, the excess variability did not require fluctuations shared between neurons. Thus, the comparatively strong temporal generalization of the population representation did not imply uniform expression of WM information within individual trials.

**Fig. 6.**
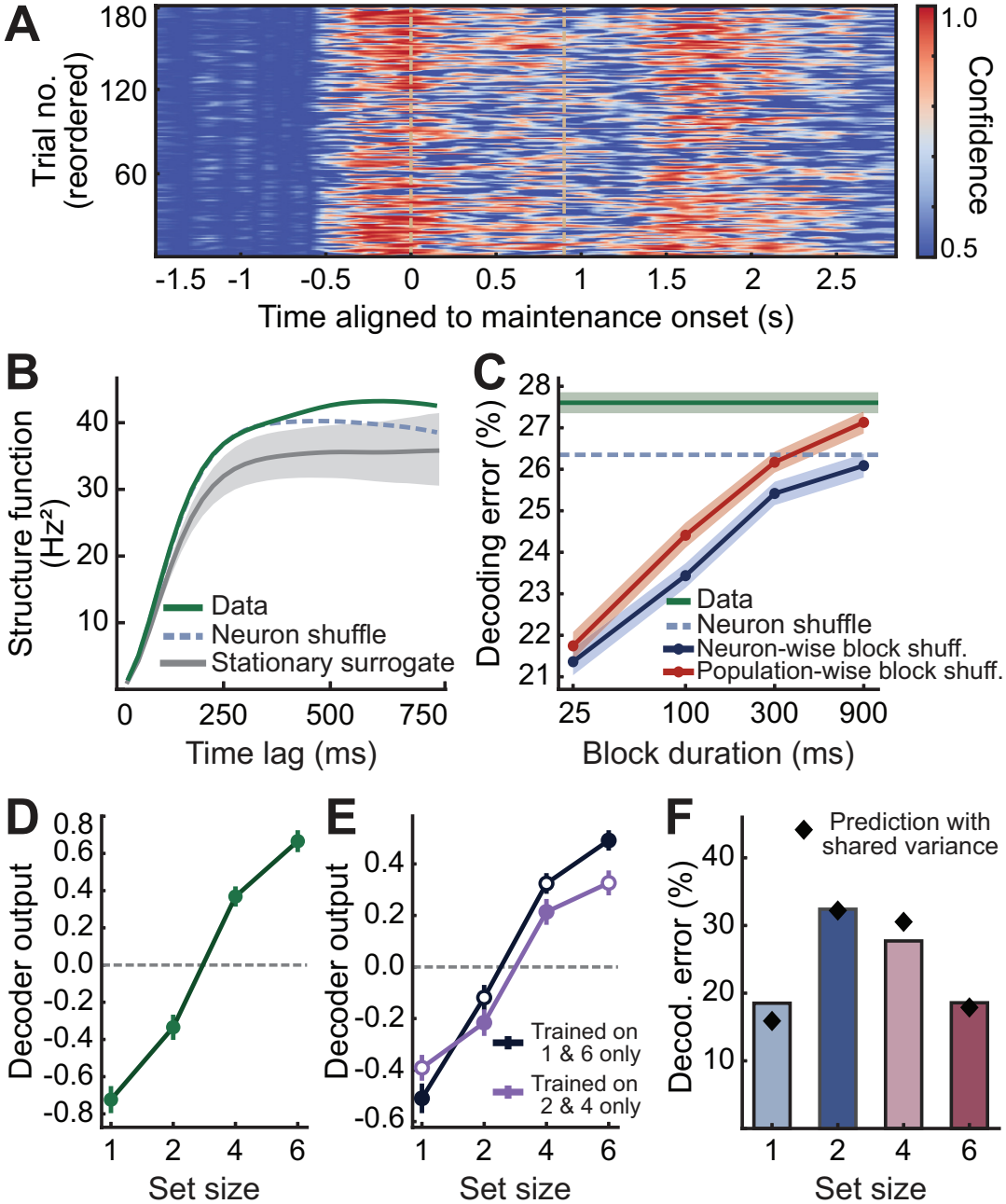
Intermittent expression and graded coding of WM load in the visual WM dataset. (A) Trial-wise decoding confidence across the task. Trials are reordered by load, with the top 90 rows corresponding to high load and the remaining 90 rows to low load. Color indicates the decoder confidence assigned to the correct load. Time is aligned to maintenance onset; dashed vertical lines mark task-phase boundaries. (B) Same as Fig. 3C for the visual WM dataset (32 random splits). (C) Percentage of maintenance windows on the wrong side of the decoder in the split-half shuffle analysis. Trials were shuffled within a half and a set size in segments of the indicated duration (block duration), either for each neuron separately (dark blue) or for all neurons together (red). Horizontal lines show the real data (green) and the data in which every neuron has its own trial order (dashed). Values are means over 32 random splits, and shading indicates *±* s.e.m. across splits. (D) Output of the low/high load decoder (decision value of the leave-one-out linear SVM, positive for high load), averaged over the windows of the maintenance period, for each set size. Data are mean *±* s.e.m. across the 45 pseudo-trials of a set size. (E) Same as (D) for decoders that were trained on two set sizes only (navy for set sizes 1 and 6, purple for set sizes 2 and 4). Filled circles mark the set sizes that were used for training (scored with leave-one-out cross-validation), and open circles the set sizes that were never shown to the decoder. (F) Percentage of trials and windows in which the leave-one-out decoder placed a trial on the wrong side of the decision boundary, for each set size (bars), and the percentage predicted from the mean decoder output of each set size under a single noise level for all set sizes (diamonds).

Applying the same criteria as in the verbal WM dataset, 65.7% of the maintenance windows were labeled as ON and 27.3% as OFF (compared to 9.5% and 75.7% in the verbal WM dataset), and 143 of the 180 pseudo-trials contained both ON and OFF periods, whereas 23 pseudo-trials were ON throughout the maintenance period. In contrast to the verbal WM dataset, ON windows were not concentrated at a particular time of maintenance, and between 55.0% and 78.9% of the pseudotrials were ON in every window (Supplementary Fig. 9E). Moreover, as in the verbal WM dataset, the two-state HMM was preferred both for the real decoding confidence and for all 30 control maps obtained with shuffled load labels (Supplementary Fig. 3D,E,G).

To further characterize the origin of these fluctuations, we examined how decoding performance changed when the correspondence of trials across neurons and the temporal structure of neuronal activity within a trial were disrupted (Fig. 6C). Specifically, decoders were trained on one half of the trials and tested on the other half, after trial identities had been permuted within each half and set size (see *Methods*). We reasoned that two sources of variability could limit the read-out of WM load on single trials, namely trial-to-trial fluctuations that are shared between simultaneously recorded neurons and trial-specific fluctuations in the activity of individual neurons. If so, removing either of them while preserving the mean load-dependent activity of each neuron should reduce the decoding error. Indeed, independently permuting trial identities across neurons within each set size reduced the percentage of incorrectly decoded windows from 27.6% to 26.3% (lower than in the real data in 27 of 32 random splits). This reduction was not observed when trial identities were permuted jointly for all neurons of a session and independently for each session (27.4%), which indicates that it reflects the correspondence of trials among neurons that were recorded together (see *Methods*). Further disrupting within-trial temporal organization by independently permuting trial identities for each neuron and each 25-ms segment reduced the decoding error to 21.4% (32 of 32 splits). A similar improvement was observed when the same permutation was applied across all neurons within each temporal segment, thereby preserving population activity patterns within segments. For both shuffling procedures, decoding errors progressively approached those of the original data as the segment duration increased. The same ordering was obtained when every neuron was scaled to unit variance before decoding (28.4%, 25.7%, and 24.0%). These results suggest that both the activity shared between simultaneously recorded neurons and the trial-specific activity of individual neurons contributed to failures of the WM read-out within individual trials. In the verbal WM dataset, in which each half comprised only 12 pseudo-trials, the decoding error was 40.5% and was only marginally reduced by the two shuffling procedures (39.8% and 38.6%, Supplementary Fig. 4), such that this analysis was not informative in that dataset.

To determine whether the population representation of WM load was categorical or graded, we examined the signed decision values of the binary load decoder separately for each set size (Fig. 6D). Although the decoder was trained to discriminate low- from high-load trials, the mean decision values increased progressively with set size (*—*0.723, *—*0.334, +0.368, and +0.666 for set sizes 1, 2, 4, and 6, respectively). This relationship remained significant within both the low-load (*ρ* = 0.388, *P* = 1.6 *×* 10^−4^) and high-load (*ρ* = 0.379, *P* = 2.3 *×* 10^−4^) categories (Spearman’s rank correlation). Thus, the population read-out captured graded differences in memory load beyond the binary distinction imposed during decoder training.

To further assess whether this graded representation generalized to set sizes excluded from decoder training, we trained separate decoders using either the two extreme set sizes (1 and 6) or the two intermediate set sizes (2 and 4; Fig. 6E). When trained on set sizes 1 and 6, the decoder assigned intermediate decision values to the unseen set sizes 2 and 4 (*—*0.119 and +0.324, respectively; *P* = 5.6 *×* 10^−10^ for the difference between the two unseen set sizes, one-sided Mann–Whitney U test). Conversely, when trained on set sizes 2 and 4, the decoder assigned more extreme decision values to the unseen set sizes 1 and 6 (*—*0.391 and +0.326, respectively; *P* = 2.7 *×* 10^−13^). The preservation of load ordering for set sizes excluded from training provides further evidence for a graded population representation of visual WM load.

The graded representation of WM load also raised the possibility that decoding reliability depended on the position of each set size relative to the decoder decision boundary. Consistent with this possibility, decoding errors were more frequent for the intermediate set sizes (32% and 28% for set sizes 2 and 4, respectively) than for the extreme set sizes (19% for both set sizes 1 and 6; Fig. 6F). Accordingly, windows were labeled as OFF more frequently for set sizes 2 and 4 (36.6% and 30.7% of the maintenance windows, respectively) than for set sizes 1 and 6 (20.8% and 21.1%). A model assuming a common level of variability across all set sizes closely reproduced this pattern, predicting decoding error rates of 16%, 32%, 31%, and 18% for set sizes 1, 2, 4, and 6, respectively. These results suggest that differences in decoding reliability across memory loads could be largely accounted for by their relative positions along a graded representational dimension, without requiring load-specific levels of variability. In the verbal WM dataset, with only 12 pseudo-trials per load condition, a graded representation could not be assessed reliably (mean decision values of *—*0.02, +0.06, and +0.10 for set sizes 4, 6, and 8, respectively, with *ρ* = 0.10 and *P* = 0.77 between set sizes 6 and 8).

Together, these findings demonstrate that intermittent WM read-out coexisted with a graded population representation of memory load in the visual WM task. The expression of WM representations fluctuated within individual trials, while the population read-out retained an ordered representation of memory load across trials.

### Neuronal coupling and behavior in ON and OFF windows

To determine whether ON and OFF periods differed in the short-latency coupling between MTL neurons, we computed jitter-corrected cross-correlograms (CCGs) for all pairs of neurons, separately for ON and OFF windows (see *Methods*). Because the pseudo-population combines neurons recorded in different sessions, most pairs were never recorded together (800,255 of 841,753 pairs in the verbal WM dataset and 168,859 of 183,921 pairs in the visual WM dataset), and a significant CCG peak in such a pair is necessarily a false positive (Supplementary Fig. 5A). Importantly, these pairs passed the significance criterion approximately as often as pairs recorded in the same session on different microwire bundles, in both ON and OFF windows and in both datasets (Supplementary Fig. 5B,C). We therefore compared pairs recorded in the same session with the rate expected from pairs recorded in different sessions, matched on the false-positive rate of each neuron. Pairs recorded together exceeded this expectation by 1.6 and 1.5 percentage points in ON and OFF windows of the verbal WM dataset, respectively, and by 0.8 and 1.0 percentage points in the visual WM dataset. This excess did not differ significantly between ON and OFF windows across sessions (*P* = 0.75, 26 sessions, and *P* = 0.52, 15 sessions, two-sided Wilcoxon signed-rank test). Consistent with this, assigning each trial the ON mask (verbal WM dataset) or the OFF mask (visual WM dataset) of another trial of the same load did not change the number of significant pairs recorded in the same session (*P* = 0.09 and *P* = 0.42, respectively, Supplementary Fig. 5D,E). Thus, we found no evidence that short-latency coupling between simultaneously recorded MTL neurons differed between ON and OFF windows.

We next asked whether the strength of the read-out on a given trial was related to behavior. Within sessions and set sizes, a load read-out computed from the spike counts of the maintenance period was not significantly larger on correct than on error trials (*P* = 0.088 in the visual and *P* = 0.89 in the verbal WM dataset), and a larger read-out was not associated with faster responses on correct trials (*P* = 0.77 and *P* = 0.93, respectively, one-sided permutation tests, Supplementary Fig. 6, see *Methods*).

In an exploratory analysis of the visual WM dataset, pairs of simultaneously recorded hippocampal and entorhinal neurons with the same load preference fluctuated together more strongly than pairs with opposite preferences, both for fluctuations of 2 to 7 Hz within a trial and for trial-to-trial fluctuations of the spike count (*P* = 0.003 for both, Supplementary Fig. 7A,B). This effect was confirmed with a second null distribution in which the two regions were decoupled (*P* = 0.003, Supplementary Fig. 7C). However, it was not observed in the verbal WM dataset when all trials of each session were used (*P* = 0.79 and *P* = 0.30 for the two measures, and *P* = 0.60 with the second null distribution, Supplementary Fig. 7D), and we therefore did not interpret it further.

Together, these results demonstrate that the intermittent expression of WM load generalized across two WM tasks that differed in stimulus modality, memory-load structure, and maintenance duration. Despite these task differences, and despite corresponding differences in the temporal stability of the population code, the single-trial read-out of WM load in both datasets fluctuated more over time than expected from a stationary code, and individual trials alternated between periods of high and low decodability during maintenance. In contrast, we found no evidence that short-latency coupling between simultaneously recorded neurons differed between ON and OFF windows in either dataset. This convergence suggests that the intermittent expression of WM information is not specific to a particular stimulus modality or task structure, and that it is not accompanied by a detectable change in fast interactions between MTL neurons.

### Intermittent read-out in the medial frontal cortex

To determine whether the intermittent expression of WM information generalized beyond the two tasks described above and beyond the MTL, we analyzed a third, independent dataset in which 21 patients maintained one to three sequentially presented images across a maintenance period of 2.5 to 2.8 s [46]. In addition to the hippocampus and amygdala, this dataset includes neurons recorded in the medial frontal cortex, and persistently active neurons have been described in both regions during this task [32, 46]. As in the first two datasets, behavioral performance varied with load. Across the 21 sessions, accuracy decreased from 91.2% for load 1 to 86.3% for load 3 (*P* = 0.012, paired Wilcoxon test, Holm-corrected), and the median reaction time increased from 1.10 to 1.22 s (*P* = 0.025, see *Methods*). Applying the same inclusion criteria and the same trial-wise decoding framework as in the first two datasets yielded 389 medial frontal neurons and 328 MTL neurons, with 35 pseudo-trials per load (see *Methods*).

A load-dependent signal could be read out on single trials from the medial frontal population. Specifically, a decoder trained to discriminate load 1 from load 3 assigned the held-out trial to the correct load in 76.5% of the 50-ms windows of the maintenance period, compared to 49.4% with shuffled labels (Supplementary Fig. 8G). The same signal was present on real trials within individual sessions (area under the ROC curve above 0.5 in 16 of 17 sessions with at least five medial frontal neurons, mean 0.69, *P* = 1.5 *×* 10^−5^, Supplementary Fig. 8F). Moreover, this read-out was graded with load. The decoder, which was trained on loads 1 and 3 only, assigned intermediate decision values to the pseudo-trials of load 2, which were excluded from training (mean decision values of *—*0.44, +0.09, and +0.45 for loads 1, 2, and 3, with *P* = 7.0 *×* 10^−9^ and *P* = 2.9 *×* 10^−6^ for the comparisons of load 2 with loads 1 and 3, respectively, one-sided Mann–Whitney U tests), as observed in the visual WM dataset (Fig. 6E).

Importantly, this read-out was intermittent in the same manner as in the MTL populations of the first two datasets (Supplementary Fig. 8A,D). Trials were ON in 55.1% and OFF in 30.0% of the windows, and no trial was ON throughout the maintenance period. Moreover, the split-half shuffle analysis yielded the same pattern as in the visual WM dataset (Fig. 6C and Supplementary Fig. 8C). Independently permuting trial identities across neurons within each load reduced the decoding error from 26.3% to 22.7%, and additionally permuting trial identities for each neuron and each 25-ms segment reduced it further to 17.2%, with the same ordering when every neuron was scaled to unit variance before decoding (28.1%, 25.3%, and 23.0%). The read-out of the medial frontal population was also more variable over time than expected from a stationary code (26.0 compared to 17.7 Hz^2^, with the real value exceeding all 100 surrogates in 32 of 32 splits, *P* = 0.020, Supplementary Fig. 8E). As in the first two datasets, surrogates in which each neuron was assigned its own trial order remained more variable than the stationary surrogates (21.1 compared to 17.7 Hz^2^, with their mean exceeding all stationary surrogates in 31 of 32 splits), indicating that the timing of spikes within single neurons was sufficient to produce excess variability in this population as well.

In contrast, the MTL population of this dataset carried only weak load information on single trials (55.8% of the windows assigned to the correct load), and only 3.8% of its windows were ON, which did not exceed chance expectations (Supplementary Fig. 8B,D). Consistent with this weak read-out, the decoder of the MTL population did not assign higher decision values to the pseudo-trials of load 2 than to those of load 1 (mean decision values of *—*0.11, *—*0.08, and +0.11 for loads 1, 2, and 3, with *P* = 0.48 and *P* = 8.6 *×* 10^−4^ for the comparisons of load 2 with loads 1 and 3, respectively, one-sided Mann–Whitney U tests). Two aspects of this dataset limit its interpretation. First, the images were presented sequentially, such that load covaried with the time elapsed since trial onset and with the predictability of the end of the list, and we therefore refer to the decoded variable as a load-dependent signal. Second, as in the first two datasets (Supplementary Fig. 6), the strength of the read-out was not related to accuracy (*P* = 0.48) or to reaction time (*P* = 0.080) in the predefined tests. Together, these results indicate that intermittent read-out on single trials is not specific to the MTL or to the two tasks described above.

### Excess variability of the read-out within individual sessions

Because the populations analyzed above combined neurons that were recorded in different sessions, we repeated the comparison with a stationary code separately for each session with at least five neurons, such that every trial was a single trial of simultaneously recorded neurons (27, 15, and 17 sessions in the verbal WM dataset, the visual WM dataset, and the medial frontal population of the third dataset, respectively, see *Methods*). As expected from the small number of neurons per session (6 to 112), the decoders of single sessions carried only weak load information in individual 50-ms windows (51.9%, 54.7%, and 54.3% of the windows assigned to the correct load). Importantly, the variance of the read-out over time within a trial nevertheless exceeded that of the stationary surrogates in 26 of 27 sessions of the verbal WM dataset (median ratio of the two variances of 1.37, *P* = 2.2 *×* 10^−8^, one-sided Wilcoxon signed-rank test across sessions), in 15 of 15 sessions of the visual WM dataset (1.10, *P* = 3.1 *×* 10^−5^), and in 15 of 17 sessions of the third dataset (1.11, *P* = 0.0055, Supplementary Fig. 10A–C). The same result was obtained when the sessions of each patient were averaged (9 of 9, 12 of 12, and 15 of 17 patients, with *P* = 0.0020, *P* = 2.4 *×* 10^−4^, and *P* = 0.0055, respectively). The signed read-out of the individual trials of each session is shown in Supplementary Fig. 11. Moreover, surrogates in which each neuron was assigned its own trial order remained more variable than the stationary surrogates in 58 of the 59 sessions (Supplementary Fig. 10D), which confirms that the timing of spikes within single neurons was sufficient to produce the excess variability in all three datasets. In contrast, the real read-out was not consistently more variable than these surrogates (more variable in 23 of 27 sessions of the verbal WM dataset, but less variable in 12 of 15 sessions of the visual WM dataset and in 15 of 17 sessions of the third dataset), and the ratio between the two increased with the number of neurons relative to the number of training trials (Spearman *ρ* = 0.64, *P* = 5.8 *×* 10^−8^ across the 59 sessions, Supplementary Fig. 10E), such that this comparison did not provide consistent evidence for fluctuations that are shared between neurons.

We also repeated the split-half shuffle analysis within sessions. Permuting trial identities for each neuron and each 25-ms segment reduced the decoding error relative to permuting them for each neuron alone in 14 of 15 sessions of the visual WM dataset and in 15 of 17 sessions of the third dataset (*P* = 1.8 *×* 10^−4^ and *P* = 1.5 *×* 10^−4^, two-sided Wilcoxon signed-rank tests across sessions, Supplementary Fig. 10G). In contrast, permuting trial identities independently for each neuron did not consistently reduce the decoding error relative to the real data (8 of 15 and 9 of 17 sessions, *P* = 0.60 and *P* = 0.49, Supplementary Fig. 10F). Thus, the contribution of the trial-specific activity of single neurons was observed within individual sessions, whereas the contribution of activity shared between simultaneously recorded neurons, which was observed in the pooled populations, was not detected within individual sessions, in which the read-out was weak. Together, these results indicate that the excess variability relative to a stationary code is present on real trials of simultaneously recorded neurons and does not result from combining neurons across sessions.

The excess variability within sessions was observed although the decoders of single sessions carried only weak load information, which raises the question of whether it is specific to the load axis. To address this, we repeated the comparison with a stationary code in the pooled populations with decoders that were trained after the load labels had been randomly permuted, such that they carried no load information (see *Methods*). With these decoders, the variance of the real read-out also exceeded that of the stationary surrogates, with a ratio of the two variances of 1.69 in the verbal WM dataset and of 1.15 in the visual WM dataset, compared to 1.70 and 1.17 with the load decoders. In the medial frontal population of the third dataset, the excess was also present with these decoders (ratio of 1.33, with the real read-out exceeding all stationary surrogates in 96 of 96 cases), but it was smaller than with the load decoders (1.47, larger with the load decoders in 30 of 32 splits). Thus, the excess variability relative to a stationary code was to a large extent not specific to the load signal, which is consistent with the finding that the timing of spikes within single neurons was sufficient to produce it.

## Discussion

How the human brain maintains information in WM in the absence of external sensory input remains a fundamental question in cognitive neuroscience. Here, we show in over 2,600 single neurons from three datasets that WM load can be reliably decoded from population activity during maintenance, but that the expression of this information is intermittent on single trials, alternating between periods of high and low decodability. Importantly, these fluctuations exceeded what is expected from a stationary code, in the pooled populations as well as on real trials within individual sessions, and they were not accompanied by detectable changes in short-latency coupling between simultaneously recorded neurons. These findings were consistently observed in MTL populations in two independent datasets involving verbal and visual WM tasks, and intermittent read-out was also present in a medial frontal population in a third dataset recorded by a different group, suggesting that intermittent expression may reflect a shared organizational principle of WM maintenance in the human brain.

Previous studies have established that persistent neuronal activity can support the maintenance of information in WM [3–6]. More recent work has expanded this framework by revealing a rich temporal organization of neuronal activity during maintenance, including heterogeneous single-neuron responses, dynamic population coding, and transient expression of mnemonic information [12, 20, 22, 23, 48]. In humans, single-neuron recordings have mostly been interpreted in terms of persistent activity [32, 33, 36–39], and persistent firing during maintenance was reported in each of the three datasets analyzed here [32, 34, 35, 46]. Our findings do not contradict these reports. Rather, they indicate that a load signal that is reliably present when activity is summarized across trials or across the maintenance period is not continuously expressed within single trials. This is in line with analyses of single neurons in such recordings, which point to irregular and bursty firing [40, 41] and to neurons that are active at specific times of the maintenance period [49], and with bursts of gamma and beta activity in human intracranial field potentials during WM delays [42]. The present study extends these observations to the single-trial read-out of neuronal populations, and tests this read-out against a stationary code.

In non-human primates, single-trial analyses of large prefrontal populations revealed that mnemonic information alternates between ON and OFF states [43], and it is debated whether OFF states constitute a distinct state of the network or fluctuations in the fidelity of activity that persists across the population [44]. Our findings bear on this question in the human brain. In the visual WM dataset, the output of the load decoder was graded with set size, and read-out failures were most frequent for the set sizes that lay close to the decision boundary, as expected when a graded and variable signal is read out with a fixed criterion. A graded read-out was also found in the medial frontal population of the third dataset, in which a decoder trained on the lowest and the highest load placed the intermediate load in between. Moreover, the comparison between one-state and two-state models preferred two states even for decoders that were trained on shuffled labels. Together, these results indicate that ON and OFF are best understood as periods of high and low decodability, and not as two discrete states of the population. They are consistent with a load representation whose strength fluctuates during maintenance, such that it is readily decodable in some periods and not in others. In this view, periods of low decodability do not need to be attributed to a separate, activity-silent mode of storage [11, 14], although our analyses do not rule out a contribution of such mechanisms. Importantly, these fluctuations were larger than expected from a stationary code with the same firing rates and the same spike counts in each trial, which indicates that they are not explained by the random timing of spikes alone.

We next considered what gives rise to these fluctuations. In the pooled populations of the visual WM dataset and of the third dataset, shuffling the trials of each neuron showed that both the activity shared between simultaneously recorded neurons and the trial-specific activity of single neurons contributed to the read-out failures. Moreover, the comparison with stationary surrogates indicates that the timing of spikes within single neurons was sufficient to produce the excess variability of the read-out in all three datasets. In addition, the excess variability was not specific to the load axis, as it was present to a similar extent with decoders that carried no load information in the verbal and visual WM datasets, and to a smaller extent in the third dataset. Together, these results suggest that the fluctuations of the read-out reflect, to a substantial degree, the trial-specific timing of spikes in single neurons. In this regard, modeling work with spiking recurrent networks has linked long neuronal timescales and WM maintenance to strong inhibitory signaling [50], which points to one circuit property that could shape the temporal structure of single-neuron activity.

Importantly, the excess variability of the read-out persisted within individual recording sessions across all three datasets (Supplementary Fig. 10A–C), indicating that this effect was not attributable solely to the construction of pseudo-populations. Within-session shuffling analyses further supported the contribution of single-neuron temporal structure to read-out failures in the visual WM and the third datasets (Supplementary Fig. 10G), whereas a contribution of activity shared between simultaneously recorded neurons was not consistently detected within sessions (Supplementary Fig. 10E,F). In these sessions, trial-wise maps of the signed read-out showed that the read-out alternated between the correct and the incorrect side of the decision boundary within individual trials, with substantial variability in the timing and duration of these periods across trials and recording sessions in all three datasets (Supplementary Fig. 11A–C). However, the limited number of simultaneously recorded neurons constrained within-session decoding performance, which precluded a reliable identification of ON and OFF periods within individual sessions. Pseudo-population analyses therefore enabled a more robust characterization of the temporal dynamics of WM load coding, while within-session analyses confirmed the excess variability of the read-out on real trials of simultaneously recorded neurons.

Beyond characterizing the temporal dynamics of WM representations, we asked whether intermittent expression was accompanied by changes in fast interactions between MTL neurons. We found no evidence that short-latency coupling between simultaneously recorded neurons differed between ON and OFF windows in either dataset. This comparison required a control for pairs of neurons that were never recorded together, because pseudo-populations combine neurons across sessions, and such pairs passed the significance criterion about as often as pairs recorded together on different microwire bundles. Without this control, differences between ON and OFF windows in the amount of data could produce differences in the number of significant pairs that do not reflect changes in coupling. Our results therefore do not support a change in short-latency coupling as the basis of intermittent expression. Importantly, the comparison of coupling between ON and OFF windows has limited sensitivity, because individual windows were brief and contained few spikes of each neuron, such that a modest change in coupling may have remained undetected. Whether intermittent expression in the MTL also involves slower or higher-order network interactions that pairwise CCGs do not capture will require simultaneous recordings from larger populations within individual participants.

An important aspect of this temporal organization is the distinction between representational stability and representational strength. Although the verbal and visual WM tasks exhibited different degrees of cross-temporal generalization, both showed pronounced fluctuations in decoding confidence during maintenance, and the relatively stable population coding scheme observed during visual WM coexisted with intermittent periods of reduced decodability. These findings suggest that intermittent expression does not necessarily require substantial changes in the underlying representational format, and they provide a complementary perspective on previous studies of stable and dynamic population coding in WM [20, 23, 24]. Moreover, the two tasks differed substantially in the nature of the memoranda, the number of items maintained, the duration of maintenance, and the requirements for retrieval, and a third task with different memoranda showed intermittent read-out in a medial frontal population. Intermittent expression is therefore unlikely to depend exclusively on the sensory properties of the memoranda or a particular experimental design. It could potentially allow neuronal populations to maintain information while remaining available for other computations [51], thereby supporting the flexibility required for concurrent cognitive operations [13, 52]. In line with this view, intracranial recordings in humans indicate that the variability of neural activity in association cortex is not merely noise, but is related to the maintenance of information in memory [53]. Whether such dynamics confer computational or energetic advantages remains an important question for future investigations.

Several limitations of the present study should be considered. First, we used WM load as a proxy for mnemonic information rather than directly decoding the identities of the memorized items, as was done in non-human primates [43, 44]. Although load-dependent activity provides a measure of how neuronal populations respond to memory demand [54], it may also reflect cognitive processes associated with task difficulty, attentional allocation, or cognitive effort [55]. Consequently, periods of reduced load decodability do not necessarily indicate that the contents of WM are no longer represented in neuronal activity. Future studies incorporating item-specific decoding will be important for determining whether intermittent expression extends to the representations of individual memoranda. Second, the population analyses relied on pseudo-populations constructed from neurons recorded across sessions and participants, whereas the studies in non-human primates analyzed large populations that were recorded simultaneously [43, 44]. Although this approach enabled us to characterize population-level representations across a large number of neurons, it does not preserve the complete structure of simultaneous neuronal activity across the pooled population. Accordingly, fluctuations observed within individual pseudo-trials should not be interpreted as direct evidence for synchronized fluctuations across the entire MTL within individual participants. Although the excess variability of the read-out was also present within individual sessions, recordings of larger simultaneously recorded populations will be important for establishing whether ON and OFF periods of the read-out emerge within individual recording sessions. Third, in the tests that were defined beforehand, the strength of the read-out on a trial was not related to accuracy or response time in any of the three datasets, in contrast to reports in non-human primates [43, 44], so that the behavioral relevance of these fluctuations in the human brain remains to be established.

Taken together, our findings support a dynamic view of WM maintenance in the human brain, in which task-relevant information that can be decoded on average is expressed intermittently on single trials, with fluctuations that exceed what is expected from a stationary code and that need not reflect discrete states of the population. Rather than maintaining information exclusively through continuously expressed firing-rate representations, neuronal populations may make WM information accessible to a firing-rate read-out only during parts of the maintenance period. Because these observations were made in datasets in which persistent activity had been reported, they suggest that persistent activity on average and intermittent expression on single trials are not mutually exclusive, but can instead be two descriptions of the same neuronal activity. By demonstrating intermittent expression in three datasets, together with controls for a stationary code and for pairs of neurons that were never recorded together, our study provides a framework for investigating how distributed neuronal populations dynamically regulate the expression of information in support of human cognition.

## Acknowledgements

This work was supported by the National Eye Institute (R01 EY025872 to N.R.) and by the Fu Foundation School of Engineering and Applied Science at Columbia University (N.R.). We are grateful to Daria Kussovska, Renee Tung, and Robert Kim for invaluable feedback on this work. We also thank Johannes Sarnthein for guidance with the Boran et al. datasets.

## Author contributions

Z.Y. and N.R. conceived and designed the study. Z.Y. performed the data analyses, and M.O. contributed to the HMM analysis. N.R. supervised the analyses and acquired funding. M.O., B.K., and S.W. contributed to the interpretation of the results. Z.Y. and N.R. wrote the original draft of the manuscript. All authors reviewed and edited the manuscript.

## Methods

### Participants and data source

We analyzed three openly available human WM datasets. In the verbal WM task, 9 patients with drug-resistant epilepsy completed 37 sessions of a modified Sternberg task (5 females; age range: 18–56 years). All patients were undergoing stereotactic depth electrode implantation into the hippocampus, entorhinal cortex and amygdala.

In the visual WM dataset, 13 patients with epilepsy undergoing pre-operative monitoring with implanted electrodes in the MTL (6 females; age range: 18–56 years) completed 16 sessions of a visual change-detection task. All patients had normal or corrected-to-normal vision, were not color-blind and were right-handed as confirmed by neuropsychological testing. The third dataset, in which patients performed a Sternberg task with images, is described below (Dataset 3). All patients provided written informed consent in the original studies, which were approved by the respective institutional review boards [34, 35, 45, 46].

### Psychophysical task and behavior

In the verbal WM dataset, each trial comprised four phases and began with a fixation period (1 s), followed by an encoding phase (2 s) in which a set of letters (load 4, 6 and 8) was presented. After encoding, participants maintained the letters across a delay interval of 3 seconds (maintenance period). During the retrieval phase, a probe letter was shown and participants indicated via button press whether the probe belonged to the previously memorized set (“IN” or “OUT”). Task difficulty was manipulated by varying WM load (set size), and trials were labeled according to their set size. Following an incorrect response, the subsequent trial was presented with a set size of 4. Behavioral performance was quantified using accuracy and response time, and trials were aligned to the onset of the maintenance period (defined as t = 0) for all neural analyses.

In the visual WM dataset, each trial comprised four phases and started with a warning signal (0.4 s) that was a red fixation dot. The fixation dot was then changed to black (0.4–0.5 s). A memory array of 1, 2, 4 or 6 colored squares was presented during encoding period (0.8 s). After the delay (maintenance period, 0.9 s), a test array with only one square changed in color was shown and participants indicated by button press (“SAME” or “DIFF”) whether the test array differed from the memory array (retrieval period, 2 s). The task consisted of fixed blocks of 24 trials repeated eight times, yielding 192 trials in total.

### Electrophysiology

Intracranial EEG (iEEG) was recorded using commercially available depth electrodes (1.3 mm diameter, 8 contacts of 1.6 mm length, 5 mm spacing between contact centers; ADTech, Racine, WI, www.adtechmedical.com). Each depth electrode carried nine microelectrodes that protruded from its tip. Signals were recorded with the ATLAS system (Neuralynx, Bozeman, MT, USA) at 32 kHz for the microelectrodes and at 4 kHz for the macroelectrode contacts. The passband was 0.5–5000 Hz in the verbal WM dataset and 1–8000 Hz in the visual WM dataset. Single-neuron activity was isolated using the Combinato spike-sorting package (https://github.com/jniediek/combinato).

In the verbal WM dataset, 1,526 single neurons were initially isolated across 9 patients and 37 recording sessions from the amygdala (AMY), hippocampus (HPC), and entorhinal cortex (EC). For population analyses, we retained sessions containing sufficient numbers of trials in each memory-load condition to support a balanced trial-sampling procedure. Specifically, sessions were required to contain at least 12 set-size-4 trials, 6 set-size-6 trials, and 6 set-size-8 trials. Of the 37 recording sessions, 29 met this criterion, containing 1,441 neurons. From each included session, we took the first 12 set-size-4 trials (low load) and the first 6 set-size-6 and 6 set-size-8 trials (high load). This yielded 12 low-load and 12 high-load trials per session, ensured that every session contributed equally to each load condition, and defined the trial set used for all population analyses.

We next applied a firing-rate criterion at the single-neuron level. Mean firing rate was calculated across the sampled trials within the analysis interval, and neurons with a mean firing rate below 0.5 Hz were excluded. After session selection and firing-rate thresholding, 1,298 neurons from 29 recording sessions remained (321 AMY, 619 HPC, and 358 EC). The same 1,298 neurons were used in all analyses, including the single-neuron analyses in Fig. 1, which used all available trials from each session. Retained neuron counts and population results were stable across independent trial draws (Supplementary Fig. 1, see *Robustness of neuron selection and decoding to trial sampling*).

In the visual WM dataset, 807 single neurons were initially isolated across 13 patients and 16 recording sessions from the amygdala (AMY), hippocampus (HPC), and entorhinal cortex (EC). For population analyses, we retained recording sessions containing sufficient numbers of trials in each memory-load condition to support the predefined trial-sampling procedure. Specifically, sessions were required to contain at least 45 trials for each set size (1, 2, 4, and 6), yielding 90 low-load and 90 high-load trials for subsequent analyses. Of the 16 recording sessions, 15 met these trial-inclusion criteria.

We next applied the same firing-rate criterion used for the verbal WM dataset. Mean firing rate was calculated across all available trials within the analysis interval and neurons with a mean firing rate below 0.5 Hz were excluded. After session selection and firing-rate thresholding, 607 neurons from 15 recording sessions remained for subsequent analyses (97 AMY, 344 HPC, and 166 EC).

Spike times were segmented according to the fixation, encoding, maintenance, and retrieval phases of each trial. For all analyses except the population peristimulus time histograms (PSTHs) analysis, firing rates were fixation-corrected separately for each neuron by subtracting that neuron’s mean firing rate during the fixation period, calculated across all trials and conditions. Thus, a single global fixation baseline was applied to all trials from a given neuron.

For the population PSTH analysis, fixation correction was performed separately for each load condition by subtracting the corresponding condition-specific mean fixation firing rate from trials of that condition. This condition-specific correction was used only for visualization of the population PSTHs. PSTHs were constructed using non-overlapping 25-ms bins. Binned firing rates were smoothed across time using a Gaussian kernel (σ = 4 bins) to reduce high-frequency fluctuations while preserving temporal variability across trials and neurons.

### Dataset 3 (Sternberg task with images)

We analyzed the publicly available dataset of Kyzar et al. [46] (DANDI:000469, version 0.240123.1806), which contains single-neuron recordings from 21 patients who performed a Sternberg task during intracranial monitoring. Only the Sternberg sessions were used (one per patient). In each trial, one to three images were presented one after another and were followed by a maintenance period of 2.5 to 2.8 s and a probe image. Because of the sequential presentation, the time from fixation onset to maintenance onset increased with load (median 2.13, 3.25 and 4.39 s for loads 1, 2 and 3 in the sampled trials). Sessions comprised 108 or 135 trials with equal numbers of trials per load. The Sternberg sessions contain 902 neurons, of which 190 were located in the hippocampus, 259 in the amygdala, 171 in the dorsal anterior cingulate cortex, 250 in the pre-supplementary motor area and 32 in the ventromedial prefrontal cortex. Hippocampal and amygdala neurons were pooled as MTL, and the remaining neurons were pooled as medial frontal cortex. Details on patients, electrode localization and spike sorting are given in the original publication.

### Trial and neuron selection in dataset 3

In two trials of one session, two successive event time stamps were identical, so that either the fixation period or the maintenance period had a duration of zero, and these trials were excluded. To construct pseudo-populations, the first 35 valid trials of each load were taken from every session, which resulted in 105 pseudo-trials (35 per load) from all 21 sessions. Neurons with a mean firing rate of at least 0.5 Hz between fixation onset and probe onset across these trials were retained (717 of 902 neurons, 328 in the MTL and 389 in the medial frontal cortex, Table 3).

### Generalized linear model (GLM) encoding analysis

To quantify load-dependent modulation at the single-neuron level, we fit Poisson generalized linear models (GLMs) to spike counts separately for each neuron and task phase. Memory load was binarized as low versus high (Verbal WM dataset: low = set size 4, high = set sizes 6/8; Visual WM dataset: low = set sizes 1/2, high = set sizes 4/6).

For the Verbal WM dataset, we fit a Poisson GLM with a log link:

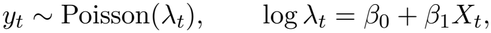

where y_t_ is the spike count on trial t and X_t_ *∈ {*0, 1*}* denotes low versus high memory load. The coefficient β_1_ quantified the strength and direction of load encoding, with β_1_ > 0 indicating greater firing at high load and β_1_ < 0 indicating greater firing at low load.

For the Visual WM dataset, because trial load exhibited temporal structure, we additionally included the load of the preceding trial as a covariate:

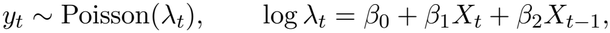

where X_t_ denotes the current-trial load and X_t_*_—_*_1_ denotes the preceding-trial load. Thus, β_1_ quantified current-load encoding after accounting for the load of the previous trial.

Significance of current-load encoding was assessed using a nonparametric permutation test (10,000 permutations). For each neuron and phase, we generated a null distribution of β_1_ by permuting the current-load labels across trials and refitting the GLM. For the Visual WM dataset, current-load labels were permuted separately within previous-load groups, thereby preserving the previous-load covariate structure. A neuron was classified as significantly load-tuned if *|*β^real^_1_*|* exceeded the (1 *—* α) quantile of the null distribution of *|*β_1_*|* (α = 0.05, two-sided).

For each region and phase, we computed the observed fraction of load-tuned neurons and compared it with a region-specific null distribution obtained by applying the same neuron-specific significance thresholds at each permutation iteration. Region-level significance was quantified using a one-sided empirical permutation P-value, defined as the proportion of permutation iterations in which the null tuned fraction was greater than or equal to the observed tuned fraction. For task periods (encoding, maintenance, and retrieval), P-values were corrected for multiple comparisons across the three regions and three task periods (nine comparisons) using the Benjamini–Hochberg false discovery rate (FDR) procedure.

### Population decoding of WM load

Population decoding was performed using a pseudo-population approach, in which activity from neurons recorded across sessions and participants was combined to construct population activity vectors. For each neuron, firing rates were computed in 25-ms bins (verbal WM dataset) or 50-ms bins (visual WM dataset) and smoothed across time using a Gaussian kernel (σ = 4 bins).

To construct the pseudo-population, the number of pseudo-trials was balanced across the two load conditions using the minimum number of available trials per condition. Population firing rates were averaged within 500-ms windows advanced in 250-ms steps, producing one firing-rate feature per neuron for each temporal window. In the verbal WM dataset, decoding was performed separately during fixation (*—*2.5 to *—*2.0 s), encoding (*—*2.0 to 0.0 s), maintenance (0.0 to 3.0 s), and retrieval (3.0 to 4.0 s), with t = 0 corresponding to maintenance onset. In the visual WM dataset, the corresponding periods were fixation (*—*1.5 to *—*0.8 s), encoding (*—*0.8 to 0.0 s), maintenance (0.0 to 0.9 s), and retrieval (0.9 to 2.9 s).

WM load was decoded using a linear support vector machine (SVM; C = 1, class-balanced). Decoding performance was evaluated using six stratified train–test splits, with 70% of pseudo-trials used for training and 30% held out for testing in each split. Features were standardized using parameters estimated from the training data and the same transformation was applied to the held-out test data. Decoding accuracy was averaged across temporal windows and train–test splits within each task phase. The procedure was repeated 100 times to obtain a distribution of decoding accuracies for each phase. Statistical significance of decoding accuracy was assessed using a one-sided empirical permutation test. The observed decoding accuracy was compared with a null distribution generated from 1,000 label permutations.

To estimate decoding performance under the null hypothesis, the same procedure was repeated after randomly permuting the training-set load labels while leaving the test labels unchanged. This preserved the population activity, class composition, train–test partitions, and preprocessing while disrupting the relationship between neural activity and WM load. Because the two load classes were balanced, theoretical chance performance was 50%. Real decoding performance was compared with the corresponding label-shuffled null distribution.

### Robustness of neuron selection and decoding to trial sampling

To determine whether the neuron set and the decoding results depended on the particular trials drawn for the pseudopopulation, we repeated the analysis with 30 random draws of trials. For each draw, 12 set-size-4, 6 set-size-6, and 6 set-size-8 trials were drawn at random from each of the 29 included sessions, the 0.5 Hz firing-rate criterion was re-applied, and the phase-wise population decoding was performed using the same parameters as in the main analysis. The number of neurons retained across the 30 draws ranged from 1,290 to 1,313 (mean 1298.5, s.d. 5.4). On average, 98.3% (range 97.5% to 99.0%) of the 1,298 neurons in the primary set were also retained in each draw, and the neurons that differed between draws were those with mean firing rates close to the 0.5 Hz threshold (on average 22 neurons excluded and 22 neurons added per draw). Decoding accuracy from each draw was compared with the label-shuffled null distribution obtained from the primary draw (see Population decoding of WM load). Decoding accuracy exceeded the 95th percentile of the null distribution in 30 of 30 draws during encoding, 29 of 30 draws during maintenance, and 15 of 30 draws during retrieval. During fixation, decoding accuracy exceeded this percentile in 1 of 30 draws (Supplementary Fig. 1).

### Cross-temporal decoding and permutation-based cluster inference

Cross-temporal decoding was performed using a linear support vector machine (SVM) classifier to quantify the temporal generalization of population codes across time. Time-resolved features were constructed using sliding windows (window length: 200 ms; step size: 100 ms). Decoding was performed in a cross-temporal manner: a classifier trained at each training window was evaluated at every testing window, producing a train-time *×* test-time decoding accuracy matrix. Decoding accuracy was estimated using leave-one-out (LOO) cross-validation across trials. Decoding performance was reported as percent accuracy, with a chance level defined as 50%.

To assess statistical significance while correcting for multiple comparisons across the two-dimensional decoding map, we used a cluster-based permutation test. A null distribution was generated by randomly permuting trial labels and recomputing the full cross-temporal decoding matrix for each permutation (1000 iterations). Decoding accuracies were converted into above-chance statistics by subtracting chance level. A voxelwise threshold was derived from the null distribution at *P* = 0.05, and supra-threshold clusters were defined using 8-connected neighborhood labeling. Cluster mass was computed as the sum of threshold-exceeding statistic values within each cluster. For each permutation, the maximum cluster mass was extracted to form a null distribution of maximal cluster statistics. Cluster-level P-values for real clusters were obtained by comparing observed cluster masses to this null distribution, and clusters with *P* < 0.05 were considered significant (family-wise error controlled).

### State-space analysis of population activity

We investigated neural population dynamics with demixed principal component analysis (dPCA) to compare phases during the WM task [47, 56]. To construct a pseudo-population suitable for state-space analyses, neurons were pooled across sessions while retaining each neuron’s session identity and anatomical label.

To obtain balanced state-space trajectories for low versus high load, we constructed pseudo-trials that matched class sample counts across neurons. For each neuron, we identified indices of low-load and high-load trials, and defined the number of pseudo-trials K as the minimum available count across neurons in both classes. For each pseudo-trial index k *∈ {*1,. .., K*}*, we paired one low-load trial and one high-load trial per neuron, yielding a tensor of shape (K *×* N *×* 2 *×* T), where N is the number of pooled neurons and T is the number of time bins. This construction ensured that each pseudo-trial contained one trial per neuron per class, enabling direct comparison of population trajectories across load conditions.

We then fit a dPCA model to the condition-averaged activity. Pseudo-trials were averaged across repetitions to obtain M *∈* ℝ^N×C×T^ (C = 2 conditions). We decomposed M into marginal components corresponding to (i) condition main effects (stimulus/load marginalization; constant across time), (ii) time main effects (constant across conditions), and (iii) the condition-by-time interaction (residual after removing grand mean and main effects). Dimensionality reduction was then performed separately for each marginalization using singular value decomposition, and a fixed number of components was retained for each subspace. Low-dimensional trajectories were obtained by projecting the marginal activity onto the corresponding neuron-space loading components, yielding component time courses for each condition. For visualization, we plotted three-dimensional trajectories using the first three interaction components, optionally subtracting each condition’s initial point to align trajectory origins.

### Data-driven segmentation of trial dynamics into discrete neural states

Given that each of the tasks was naturally divided into 4 temporal phases (fixation, encoding, maintenance and recall), we decided to test whether the temporal structure of population activity could be recovered in an unsupervised manner, without providing the model with any information about when task phases occurred or how many there were, and whether a homogeneous maintenance phase or distinct sub-states within maintenance would be identified. We fit a dPCA model as described in the previous section to binned and smoothed data (bin size = 50 ms, Gaussian kernel σ = 5 bins). This procedure was repeated across 100 stratified 50/50 train/test splits of trials, with dPCA fit on the training data and the resulting low-dimensional trajectory averaged across both splits before being passed to the HMM. On each split, a Gaussian HMM was applied to this trajectory to segment the trial into discrete neural states, with k = 2 to 9 states, and the test set log-likelihood was computed for each value of k. One restriction applied to the HMM fit was the duration of the baseline phase: the solution was considered valid if the first identified phase was between 0.8 and 1.5 s for the verbal dataset and between 0.3 and 0.8 s for the visual dataset. For each value of k, 20 random restarts were attempted and the solution with the highest log-likelihood that satisfied the validity condition was retained. If no valid solution was found across all 20 restarts, that train/test split was excluded from further analysis for that value of k.

### Trial-wise time-resolved decoding

To quantify within-trial fluctuations in the strength of the load representation, operationalized as the confidence of a decoder of WM load, we performed trial-wise, time-resolved decoding and used the resulting decoding confidence to label each time window as “ON” or “OFF”. This trial-resolved approach is necessary because population-level decoding averaged across trials can obscure substantial trial-to-trial variability in when and how strongly information is expressed. In particular, concept neurons in the human MTL can be reactivated after periods of activity silence during WM [57], and mnemonic information is expressed intermittently in the prefrontal cortex of non-human primates [43]. Identifying windows of above-chance decodability within individual trials therefore provides an operational measure of when the load signal is expressed.

Neural activity was represented as a trial *×* neuron *×* time-bin tensor. Spiking activity was binned in 25-ms bins, and time-resolved decoding features were constructed using a 50 ms sliding window advanced in 25 ms steps. For each time window, binned activity was averaged across bins within the window to produce a trial *×* neuron feature matrix for classification. We trained a linear SVM using leave-one-out (LOO) cross-validation across trials. In each LOO fold, the classifier was trained on all trials except one and evaluated on the held-out trial. We used probabilistic outputs (`probability=True`) and defined decoding confidence for a given trial and time window as the predicted probability assigned to the true label of the held-out trial. This produced a trial-by-time confidence matrix **C** *∈* [0, 1]^Ttrials×Twin^, where each entry reflects trial-specific evidence for the correct class at that moment in time. Confidence values were visualized as a heatmap (trials *×* time).

To assess whether decoding confidence exceeded chance expectations at each trial and time window, we generated a permutation-based null distribution using label shuffling restricted to the training set in each LOO fold. Specifically, for each permutation iteration, training labels were randomly permuted within each LOO split, the decoder was fit on the shuffled training labels, and the probability assigned to the held-out trial’s true label was recorded. Repeating this procedure for 100 iterations yielded a null stack **C**^null^ *∈* [0, 1]^Ttrials×Twin×Nperm^. For each trial and time window, one-sided P-values were computed as *P* = Pr(C^null^ *≥* C^real^), estimated as (k+1)/(n+1), where k is the number of the n = 100 null confidence samples that were greater than or equal to the observed confidence. Windows with *P* < 0.05 were labeled ON, windows with *P* > 0.20 were labeled OFF, and the remaining windows were left unlabeled. The same formula and the same thresholds were used in all three datasets.

### Timing of ON windows

To assess whether ON windows occurred at consistent times across trials in the verbal WM dataset, we computed the percentage of trials that were ON in each 50-ms window of the maintenance period. As a reference, the whole trial-wise decoding analysis was repeated 120 times after the load labels had been randomly permuted across pseudo-trials (one permutation per repetition), yielding 120 confidence maps without load information. For this analysis, the P value of each trial and window was computed against the label-shuffle null distribution of the original analysis, pooled over the trials of that window (2,400 values per window), as (100f + 1)/101, where f is the fraction of the pooled null values that were greater than or equal to the observed confidence. Windows with *P* < 0.05 were labeled ON, such that the real map and the shuffled-label maps were labeled with the same rule. With this rule, 8.5% of the windows of the real map were ON, compared to 9.5% with the trial-specific null distribution of the main analysis. The largest percentage of trials that were ON in any window was compared between the real map and the 120 shuffled-label maps, and the P value was computed as the number of shuffled-label maps with a value greater than or equal to that of the real map plus one, divided by 121. In the visual WM dataset, the percentage of pseudo-trials that were ON in each window of maintenance was computed from the ON labels of the main analysis (Supplementary Fig. 9E).

### Graded load code

To assess whether the load signal was graded with set size, we used the decision value of the leave-one-out linear SVM (positive for high load) in place of the probability of the true label. For each pseudo-trial, the decision value was averaged over the windows of the maintenance period, and its relation to set size was assessed using Spearman’s rank correlation within the low-load and within the high-load condition. To determine whether the ordering of the set sizes depended on the two load categories used for training, decoders were trained on two set sizes only (1 and 6, or 2 and 4) in the non-overlapping 50-ms windows of the maintenance period. Trials of the two trained set sizes were scored with leave-one-out cross-validation, and trials of the two remaining set sizes were scored with the decoder trained on all trials of the trained set sizes. The decision values of the two remaining set sizes, averaged over windows for each trial, were compared using a one-sided Mann–Whitney U test. Finally, to assess whether the decoding error of each set size was consistent with a common level of variability, we computed for each set size the percentage of trials and windows in which the leave-one-out decision value fell on the incorrect side of the decision boundary, and compared it with 1 *—* Φ(*|*µ_s_*|*/σ), where µ_s_ is the mean decision value of set size s across trials and windows, σ^2^ is the variance of the decision value across trials and windows, averaged over set sizes, and Φ is the cumulative distribution function of the standard normal distribution.

### Split-half shuffle analysis

To determine which aspects of population activity gave rise to failures of the read-out, the pseudo-trials were randomly split into two halves within each set size (32 random splits in the visual and 20 in the verbal WM dataset). Within each half and each set size, trial identities of the binned spike counts were permuted in one of three ways before smoothing and baseline subtraction. First, trial identities were permuted independently for each neuron, which preserved the activity of each neuron within a trial and removed the correspondence of trials across neurons. Second, the trial was divided into segments of a given duration aligned to maintenance onset (25, 100, 300, or 900 ms in the visual WM dataset, and 25, 100, 300, 1,000, or 3,000 ms in the verbal WM dataset), and trial identities were permuted independently for each neuron and each segment, which additionally removed the relation between the segments of a trial within a neuron. Third, trial identities were permuted independently for each segment but jointly for all neurons, which preserved the correspondence across neurons and removed the relation between the segments of a trial. Because the permutations were restricted to trials of the same half and the same set size, they left the mean activity of every neuron at each time point and set size unchanged. For each condition, a linear SVM was trained on one half and tested on the other half in each 50-ms window of the maintenance period, in both directions. We report the decoding error, defined as the percentage of trials and windows in which the decision value of the tested trial fell on the incorrect side of the decision boundary, averaged over splits. As a control for the unequal weighting of neurons by the decoder, the analysis was repeated in the visual WM dataset after the smoothed firing rate of every neuron had been scaled to zero mean and unit variance across all trials and time bins of the maintenance period. The scaling was computed on the real data and was kept fixed for the permuted data. The improved decoding after shuffling was expected to persist after standardization if it was not primarily driven by differences in the scale of firing-rate fluctuations across neurons.

### Comparison with a stationary code

To assess whether the single-trial read-out fluctuated more over time than expected from a stationary code, the trials were randomly split into two halves within each set size (20 splits in the verbal WM dataset and 32 splits in the visual WM dataset and in dataset 3, the same splits as in the split-half shuffle analysis). For each 50-ms window of the maintenance period, a linear SVM was trained on one half of the real data and was then applied, without retraining, to the held-out half. The read-out of a held-out trial in a given window was defined as the projection of the population vector onto the unit normal of the decoder, relative to the decision boundary (in Hz), with positive values on the side of the correct class. For each held-out half and each set size, the mean time course across trials was subtracted, and two quantities were computed from the residual read-out: the variance over the windows of a trial, averaged over trials, and the structure function, defined as the mean squared difference between the read-out in two windows of the same trial as a function of their temporal separation. Surrogate data were generated within each held-out half and set size, and only in the 25-ms bins that entered the maintenance windows. In the stationary surrogates, the assignment of the spikes of each neuron to time bins was randomly permuted across all of its spikes, such that each trial retained its number of spikes and each bin retained its number of spikes across trials. Under the null hypothesis that the spike times of a neuron are exchangeable across trials given these counts, the real data and the surrogates are exchangeable. Accordingly, a P value was obtained for each split as the number of surrogates with a value greater than or equal to that of the real data plus one, divided by the number of surrogates plus one, with 100 surrogates per split. Because the splits share trials, the P values of the splits were combined as twice their median, which remains valid under arbitrary dependence between them [58]. In two further sets of surrogates, trial identities were permuted independently for each neuron across the whole maintenance period (50 per split), which preserved the time course of each neuron within a trial and removed the matching of trials across neurons, or independently for each neuron and each 25-ms bin (20 per split). Three controls were performed. First, to verify that the procedure does not by itself produce a difference, stationary surrogates were treated as data, including the training of the decoders, and were compared with surrogates generated from them (6 splits per dataset, 40 surrogates per split). These surrogate datasets exceeded all of their own surrogates in 0 of 18 splits. Second, the analysis was repeated after scaling every neuron to zero mean and unit variance across all trials and bins of the maintenance period (20 surrogates per split). Third, the analysis was repeated with a single decoder that was trained on the activity averaged over the maintenance windows. Applied to the held-out trials of the visual WM dataset, the same decoders yielded a decoding error of 27.6% for the real data, 26.4% for the stationary surrogates, and 23.6% when trial identities were permuted independently for each neuron and each 25-ms bin, such that most of the reduction produced by the 25-ms permutation was recovered when each trial retained its spike counts. Finally, to assess whether the excess variability was specific to the load axis, the comparison with the stationary surrogates was repeated with decoders that were trained after the load labels had been randomly permuted within the training half (three permutations per split), such that they carried no load information (decoding error of 49.7%, 50.3%, and 50.2% in the verbal WM dataset, the visual WM dataset, and dataset 3, respectively). The same held-out trials and the same stationary surrogates (40 per split) were read out with the load decoders and with the decoders trained on permuted labels. With the decoders trained on permuted labels, the real read-out exceeded all 40 stationary surrogates in 60 of 60, 77 of 96, and 96 of 96 cases (splits by permutations), and the ratio between the variance of the real read-out and the mean variance of the stationary surrogates was 1.69, 1.15, and 1.33, compared to 1.70, 1.17, and 1.47 with the load decoders. This ratio was larger with the load decoders than with the decoders trained on permuted labels (mean of the three permutations) in 10 of 20, 20 of 32, and 30 of 32 splits.

### Analyses within sessions

To test whether the excess variability of the read-out depended on combining neurons across sessions, the comparison with a stationary code was repeated separately for each session. For each session with at least five neurons of the respective population (27 of 29 sessions with 1,294 of the 1,298 neurons in the verbal WM dataset, all 15 sessions in the visual WM dataset, and 17 of 21 sessions with 383 of the 389 medial frontal neurons in dataset 3), the population consisted of the neurons recorded in that session. The trials were those that entered the pooled population (24, 180, and 70 trials, respectively), such that each of them was a single trial of simultaneously recorded neurons. All other steps were identical to the analysis of the pooled populations, including the time bins and windows, the decoders, the surrogates, and the variance of the read-out over the windows of a trial. Specifically, for each of 10 random splits of the trials, decoders were trained on one half of the real trials and were applied to the held-out real trials, to 100 stationary surrogates, and to 50 surrogates in which trial identities were permuted independently for each neuron. For each session, the variance was averaged across splits, and a P value was obtained as twice the median of the P values of the splits, as for the pooled populations. Across sessions, the variance of the real read-out was compared with the mean variance of the surrogates using an exact one-sided Wilcoxon signed-rank test. Because several sessions were recorded in the same patient in the verbal and visual WM datasets, this test was repeated after averaging the sessions of each patient (9, 12, and 17 patients). The comparison between the real data and the surrogates with neuron-specific trial order was two-sided (*P* = 6.3 *×* 10^−5^, *P* = 0.0020, and *P* = 6.6 *×* 10^−4^ for the three datasets). The ratio between these two variances was related to the number of neurons of a session divided by the number of trials in the training half (12, 90, and 35) using Spearman’s rank correlation across the 59 sessions. In the pooled populations, this ratio was 1.24, 1.03, and 1.24 for the three datasets, respectively. As a control, in two splits per session, a stationary surrogate was treated as data, including the training of the decoders, and was compared with 40 surrogates generated from it. These surrogate datasets exceeded all of their own surrogates in 3 of 118 tests (2.9 expected by chance).

The split-half shuffle analysis was repeated for the same sessions and the same 10 splits, with trial identities permuted independently for each neuron, or independently for each neuron and each 25-ms segment. For each session, the decoding error was averaged across splits, and the conditions were compared across sessions using exact two-sided Wilcoxon signed-rank tests. With one value per patient, the additional permutation of the 25-ms segments reduced the decoding error in 11 of 12 patients of the visual WM dataset (*P* = 9.8 *×* 10*^—^*^4^), and the permutation for each neuron alone in 5 of 12 patients (*P* = 0.91). In the verbal WM dataset, in which this analysis was not informative in the pooled population, neither comparison was significant across sessions (*P* = 0.062 and *P* = 0.11).

Finally, in the pooled populations, permuting trial identities independently for each neuron removes not only the correspondence of trials among the neurons of a session, but also the assignment of the trials of different sessions to the same pseudo-trial. To separate the two, we permuted trial identities jointly for all neurons of a session and independently for each session, within each half and set size, which removes only the latter. This left the decoding error close to that of the real data (27.4% compared to 27.6% in the visual WM dataset, and 25.8% compared to 26.3% in dataset 3), and the error after the neuron-specific permutation (26.3% and 22.7%) was lower than after the session-specific permutation in 29 of 32 and in 32 of 32 splits, respectively.

### Hidden Markov Models (HMMs)

To characterize the temporal structure of population activity, we modeled the time-resolved decoding confidence y_1:T_ = *{*y_1_, y_2_,. .., y_T_ *}* (y_t_ denotes the confidence at time point t and T is the number of bins within the analyzed phase) using HMMs with either one or two latent states.

The one-state model assumes that decoding confidence arises from a single stationary process without discrete state transitions:

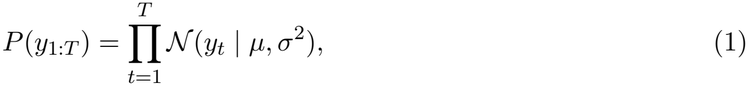

where µ is the mean decoding confidence across time, reflecting the average level of decodability, and σ^2^ is the variance, capturing fluctuations around the mean. Under this model, all observations are independent and identically distributed (i.i.d.). The two-state model assumes that decoding confidence is generated by a sequence of latent discrete states z_1:T_ = *{*z_1_, z_2_,. .., z_T_ *}* (each z_t_ *∈ {*1, 2*}* represents one of two hidden states) with transitions between states over time:

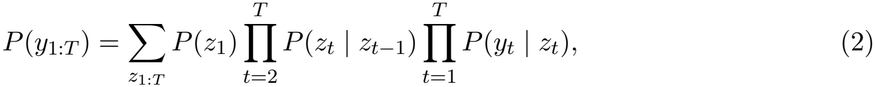

where P(z_1_) is the initial state distribution, P(z_t_ *|* z_t_*_—_*_1_) defines the state transition probabilities, parameterized by a 2 *×* 2 transition matrix A, where A_ij_ = P(z_t_ = j *|* z_t_*_—_*_1_ = i), and P(y_t_ *|* z_t_) is the emission distribution. Model parameters *{*µ, σ^2^*}* for the one-state model, and 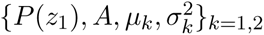 for the two-state model, were estimated using the expectation-maximization (EM) algorithm, which iteratively maximizes the data likelihood by alternating between estimating the posterior distribution over latent states (E-step) and updating model parameters (M-step). Model comparison was performed using the Bayesian Information Criterion (BIC):

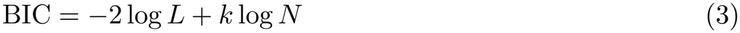

where L is the maximized likelihood of the model, k is the number of free parameters, and N = T is the number of observations. Lower BIC values indicate a better trade-off between goodness-of-fit and model complexity.

To ensure robustness, we repeated the analysis using 30 independently resampled pseudo-populations and compared the mean BIC between the one- and two-state models across resamples. For the verbal WM dataset, the confidence maps that entered the HMMs were computed with 20-ms bins, a Gaussian kernel with σ = 5 bins and decoding windows of 40 ms stepped by 20 ms, which yielded 150 bins in maintenance. For the visual WM dataset, the confidence map of the trial-wise decoding analysis was used (36 windows). To test whether the comparison between the one-state and the two-state model can distinguish a population with two states from a population without them, the comparison was repeated on two sets of control maps, for which the whole decoding analysis was rerun (60 maps of each kind in the verbal and 30 in the visual WM dataset). In the first set, the load labels were randomly permuted across pseudo-trials, so that the maps contained no load information. In the second set, the labels were retained and every neuron was assigned its own random trial order within each set size, which preserved the activity and the load information of each neuron and removed everything that the neurons did together on a trial. For the control maps and for the real map in this comparison, the two-state model was fit from four random initializations and the fit with the lowest BIC was retained.

### Relation of the read-out to behavior

To relate the strength of the load signal on a trial to behavior, we computed a load read-out for every trial of every session with at least five neurons, without pooling across sessions. In the verbal WM dataset, all trials of each included session were used (1,430 trials in 29 sessions, of which 27 had at least five neurons), and in the visual WM dataset, the 180 trials of each session that entered the pseudo-population (2,700 trials in 15 sessions). For each trial, the spike count of every neuron in the maintenance period was expressed as its deviation from the midpoint between the mean counts of the low-load and the high-load trials, in units of the pooled standard deviation, and was weighted by the load preference of the neuron, defined as the difference between the mean counts of the high-load and the low-load trials divided by the pooled standard deviation. The means and standard deviations were computed from all other trials of the session, so that a trial did not contribute to its own weights. The read-out was the sum of these weighted deviations across neurons, divided by the square root of the sum of the squared load preferences, and was signed such that positive values corresponded to the correct load condition. This read-out separated low from high load in 12 of the 27 sessions of the verbal WM dataset and in 10 of the 15 sessions of the visual WM dataset (*P* < 0.05, one-sided Mann-Whitney U tests). The read-out and two tests were defined before the behavioral data were examined. The first test asked whether the read-out was larger on correct than on error trials, and the second test whether a larger read-out was associated with a shorter response time on correct trials. Both tests were performed within strata defined by session and set size, so that differences between sessions or set sizes could not produce an effect. Within each stratum with at least five trials, the ranks of the read-out and the behavioral variable (correct or error, or the rank of the response time) were standardized, and the test statistic was the mean of their correlations across strata, weighted by the number of trials. One-sided P values were obtained from 5,000 permutations of the behavioral variable within strata. Both tests were repeated after a third-order polynomial in trial order had been removed from the read-out and from the behavioral variable (accuracy, or the logarithm of the response time) within each session, which did not change the results. The P values are reported without correction for multiple tests. The same two tests were also defined for the co-fluctuation of hippocampal and entorhinal neurons on a trial (see below), and were not significant either (all *P* > 0.18).

### Co-fluctuation of hippocampal and entorhinal neurons

In an exploratory analysis, we asked whether pairs of simultaneously recorded neurons with the same load preference fluctuated together more than pairs with opposite preferences. Spike counts of the maintenance period were computed in 10-ms bins for each session with at least four neurons. The trials of a session were randomly split into two halves within each set size. In one half, the load preference d_n_ of each neuron was computed as the difference between its mean spike counts in high-load and low-load trials divided by the pooled standard deviation. In the other half, the correlation r_nm_ of each pair of neurons was computed in two ways. For fluctuations within a trial, the mean time course of the corresponding set size and the mean of each trial were subtracted, the residual was multiplied by a Hann window, and the correlation was computed from the Fourier coefficients between 2 and 7 Hz. For fluctuations from trial to trial, the correlation was computed from the spike counts of the whole maintenance period after subtraction of the mean of each set size. The two halves were then exchanged. The statistic was ∑d_n_d_m_r_nm_/∑ *|*d_n_d_m_*|* over all pairs of a given type, for example all pairs of one hippocampal and one entorhinal neuron of the same session, and is positive when neurons with the same preference fluctuate together more than neurons with opposite preferences. It was averaged over 40 random splits. The null distribution was obtained from 300 repetitions of the same analysis with randomly permuted load labels, each averaged over 6 of the 40 splits, and the one-sided P value was computed as the number of repetitions with a value at least as large as that of the real data plus one, divided by 301. In a second test, the statistic for the fluctuations within a trial was computed with leave-one-trial-out estimates of the load preferences, and the null distribution was obtained by assigning the entorhinal neurons the trials of the same set size in a different order (300 repetitions), which removed any relation between the two regions and left everything else unchanged. In the visual WM dataset, the 180 trials of each session that entered the pseudo-population were used, and in the verbal WM dataset, all trials of each session.

### Decoding and shuffle analysis in dataset 3

Spike counts were computed in 25-ms bins from 1 s before to 3 s after maintenance onset and were smoothed with a Gaussian kernel (σ = 100 ms). The mean firing rate of each neuron during the first 0.9 s of fixation was subtracted. All analyses used the 100 windows of 50 ms (stepped by 25 ms) that started within the first 2.5 s of the maintenance period, and compared load 1 with load 3 (70 pseudo-trials). The trial-wise decoding confidence, the label-shuffle null distribution and the definition of ON and OFF windows were identical to those used for the verbal and visual WM datasets. An ON or OFF period was defined as a run of consecutive ON or OFF windows within a trial. The split-half shuffle analysis was also identical, with segments of 25, 100, 300, 1,000 and 2,500 ms and 32 random splits. As a control, the same analysis with randomly assigned labels yielded between 49.5% and 50.4% of the windows on the wrong side in all conditions (12 splits). The chance level of the decoder (Supplementary Fig. 8G) was estimated by repeating the leave-one-out decoding 100 times with shuffled labels on every fifth window. Three further controls were run. First, the same decoder applied to the fixation period, before any image was shown, was correct in 52.0% of the windows in the medial frontal population and in 47.8% in the MTL population. On every fifth window, where the label-shuffle distribution was computed, the value for the medial frontal population was 51.6% and was reached by 30 of 100 label shuffles. Second, the results did not depend on which trials were sampled. With the last 35 or a random 35 valid trials of each load, the decoder was correct in 77.1% and 75.2% of the maintenance windows in the medial frontal population. Third, to control for the unequal weighting of neurons by the decoder, the leave-one-out decoding and the split-half analysis were repeated after the smoothed firing rate of every neuron had been scaled to zero mean and unit variance across all trials and time bins of the maintenance period. The scaling was computed on the real data without the use of labels and was kept fixed for all shuffle conditions. With scaled neurons, the decoder was correct in 75.1% of the maintenance windows in the medial frontal population. To test whether the read-out was graded with load, decoders were trained on the 70 pseudo-trials of loads 1 and 3 in each of the 100 windows and were applied to the 35 pseudo-trials of load 2, which were never used for training. The pseudo-trials of loads 1 and 3 were scored with leave-one-out cross-validation. The decision values were averaged over the windows for each pseudo-trial, and those of load 2 were compared with those of load 1 and of load 3 with one-sided Mann-Whitney U tests.

### Read-out within sessions and relation to behavior in dataset 3

For each session with at least five neurons, we computed the same trial-wise read-out as in the behavioral analysis of the verbal and visual WM datasets, from the spike counts in the first 2.5 s of the maintenance period and from all valid trials with load 1 or load 3. The separation between the two loads was quantified as the area under the ROC curve and was tested across sessions with a one-sided exact Wilcoxon signed-rank test against 0.5. The relation of the read-out to accuracy and to response time was tested as for the verbal and visual WM datasets (21 sessions, 1,780 trials, 201 errors). The effect of load on behavior was assessed as in the first two datasets, using paired Wilcoxon tests across the 21 sessions with Holm correction across the three pairs of loads. Accuracy and response time were computed for each load from all valid trials of a session. Because single responses took up to 30.8 s, the response times of a session were summarized by their median rather than their mean. Accuracy was 91.2%, 88.6%, and 86.3% for loads 1, 2, and 3 (*P* = 0.16, *P* = 0.012, and *P* = 0.14 for loads 1 and 2, 1 and 3, and 2 and 3, respectively), and the median response time was 1.10, 1.15, and 1.22 s (*P* = 0.082, *P* = 0.025, and *P* = 0.0030). The mean response time, which is sensitive to these long responses, did not differ significantly between loads (1.41, 1.37, and 1.45 s, all *P* > 0.28).

### Cross-correlograms (CCGs)

To quantify fast-timescale functional coupling, we computed CCGs for all pairs of neurons in the pseudo-population. Pairs recorded in different sessions were used to estimate the rate of false positives (see below). Spike trains were binned at 1-ms resolution and represented as binary sequences x_j_^i^(t) *∈ {*0, 1*}*, where i indexes trials and j indexes neurons. For each pair (j, k) and condition c, CCGs were calculated across trials and normalized by the geometric mean of lag-aligned spike counts:

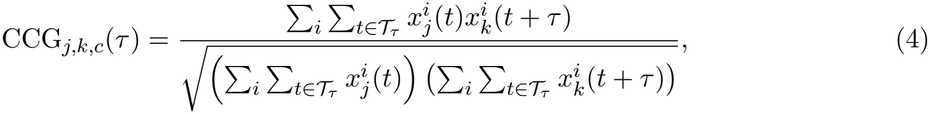

where τ denotes temporal lag and *T*_τ_ contains valid overlapping time bins.

To remove correlations arising from slower firing-rate fluctuations, we applied a deterministic PSTH-weighted jitter correction using non-overlapping 25-ms windows. Within each window, the expected spike activity was estimated by redistributing each trial’s spike count according to the trial-averaged PSTH:

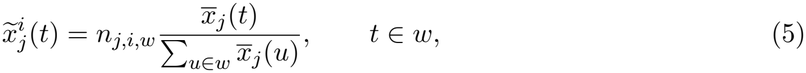

where n_j,i,w_ is the observed spike count in window w and x̄_j_(t) is the trial-averaged PSTH. This procedure preserves spike counts within each jitter window while accounting for shared temporal firing structure. The jitter-predicted CCG was computed using the same normalization as the original CCG, and the corrected CCG was obtained by subtraction:

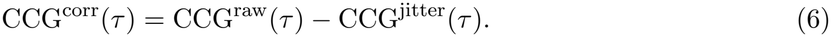

Significant functional coupling was defined as a peak in the corrected CCG within *±*10 ms of zero lag (excluding zero) exceeding the baseline mean by seven standard deviations (µ_base_ + 7σ_base_). Baseline statistics were estimated from lags with 50 < |*τ*| ≤ 100 ms.

To compare coupling between ON and OFF windows, CCGs were computed separately during ON and OFF windows. Trial-wise masks derived from temporal decoding confidence were applied to the spike trains, setting activity outside the corresponding windows to zero. Original and jitter-predicted CCGs were then calculated independently for each condition.

Because neurons recorded in different sessions cannot interact, a significant peak in the CCG of such a pair is a false positive, and these pairs were used to estimate the rate of false positives. A pair was testable in a condition when both neurons spiked and the baseline of the corrected CCG was not flat, that is, the observed and jitter-predicted coincidences differed at one or more baseline lags. For each neuron, we computed the fraction of its testable pairs with neurons from other sessions that passed the significance criterion, and divided the neurons into 12 groups of equal size by this fraction. Each testable pair recorded in the same session was assigned the pass rate of the testable pairs from different sessions between the same two groups, and the excess was defined as the percentage of testable pairs recorded in the same session that passed, minus the percentage expected from these rates. Low- and high-load trials were combined. The excess was compared between ON and OFF windows across the sessions with at least 20 testable pair-conditions recorded in the same session in ON windows and at least 20 in OFF windows (26 sessions in the verbal WM dataset and 15 in the visual WM dataset), with a two-sided exact Wilcoxon signed-rank test. In a second control, the mask with less data (ON in the verbal WM dataset and OFF in the visual WM dataset) was given, for every trial, to another trial of the same load, such that the amount of data, the durations of the periods and their positions within the trial were preserved, while the correspondence between the spikes of a trial and its own mask was removed (100 shuffles in the verbal and 80 in the visual WM dataset). The number of significant pairs recorded in the same session was compared with this distribution, and the P value was computed as the number of shuffles that deviated from the shuffle mean at least as much as the real data plus one, divided by the number of shuffles plus one. Because ON windows occurred at similar times across trials in the verbal WM dataset, 41% of the moved ON mask still fell on ON windows of the new trial, compared to 28% of the moved OFF mask in the visual WM dataset.

## Data availability

The verbal WM dataset (Boran et al., 2020) is available from G-Node at https://doi.gin.g-node.org/10.12751/g-node.d76994/ and the visual WM dataset (Boran et al., 2022) at https://gin.g-node.org/USZ_NCH/Human_MTL_units_visual_WM/. Dataset 3 is available from the DANDI Archive (https://doi.org/10.48324/dandi.000469/0.240123.1806).

## Code availability

Analysis code is available at: https://github.com/ZelinYU/Intermittent-representation-WM.

