## Supplementary materials for "Working memory is intermittently represented in human neurons across tasks and brain regions"

### Supplementary Figures

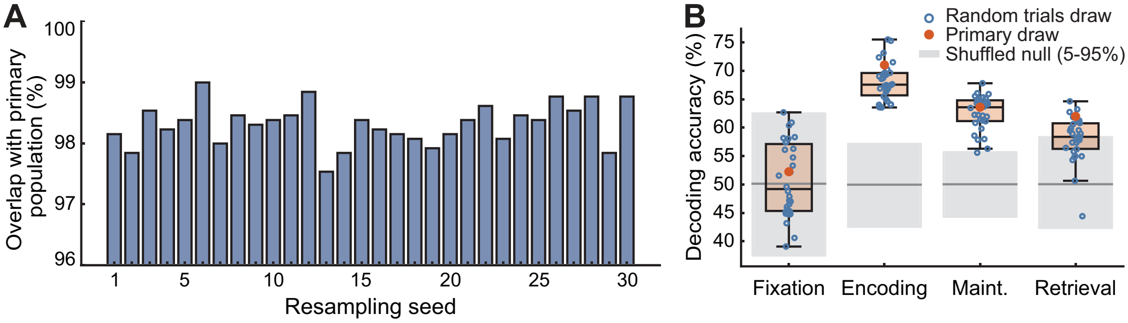


**Supplementary Fig. 1 |** Robustness of neuron selection and population decoding to trial sampling. (A) Percentage of the primary set of 1,298 neurons that was recovered in each of the 30 random draws. Retained counts ranged from 1,290 to 1,313 (mean 1,298.5, s.d. 5.4), and overlap with the primary set ranged from 97.5% to 99.0% (mean 98.3%). (B) Decoding accuracy for WM load during each task epoch across 30 random draws of 12 set-size-4, 6 set-size-6, and 6 set-size-8 trials per session. Each open circle denotes the mean decoding accuracy of one draw (100 iterations). Boxes denote the median and interquartile range across draws, and whiskers extend to 1.5 times the interquartile range. Filled circle denotes the primary draw used in Fig. 2A. Gray bands denote the 5th to 95th percentile of the label-shuffled null distribution for the primary draw, and the horizontal line denotes its mean. Decoding accuracy exceeded the 95th percentile of the null distribution in 1/30 draws (fixation), 30/30 (encoding), 29/30 (maintenance), and 15/30 (retrieval).

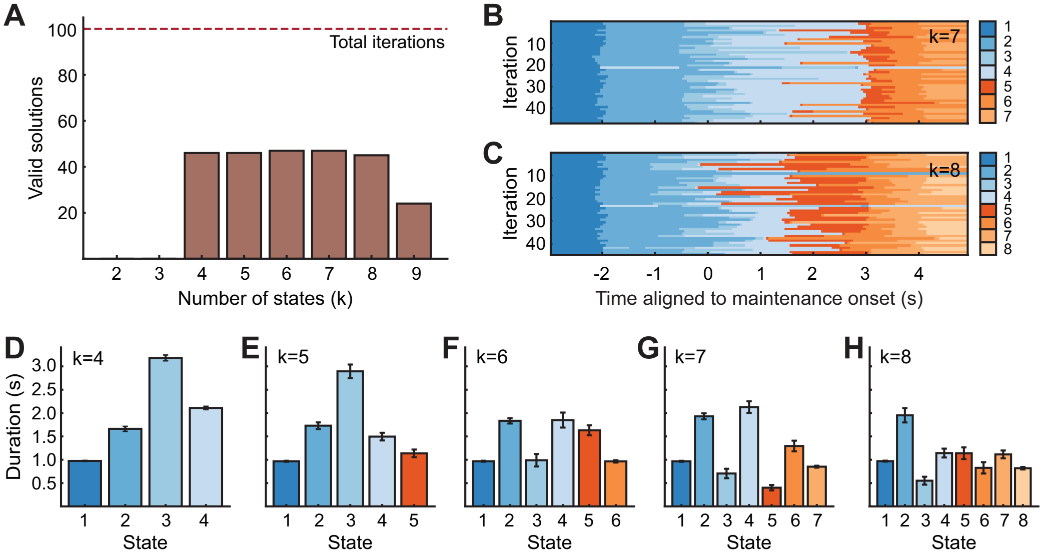


**Supplementary Fig. 2 |** Temporal dynamics and data-driven HMM segmentation of population activity during verbal WM. (A) Histogram of valid HMM solutions as a function of the number of hidden states ($k = 2$–$9$). The red dashed line indicates the total number of iterations (100). (B,C) Same as Fig. 2F–H. Inferred HMM state sequences across repeated model fits for (B) $k = 7$, and (C) $k = 8$. Each row represents an independent model-fitting iteration, and colors denote inferred latent states. Time is aligned to maintenance onset. (D–H) Mean duration of individual hidden states across valid solutions for HMMs with four to eight hidden states ($k = 4$–$8$), respectively. Error bars indicate $\pm$ s.e.m. across valid solutions.

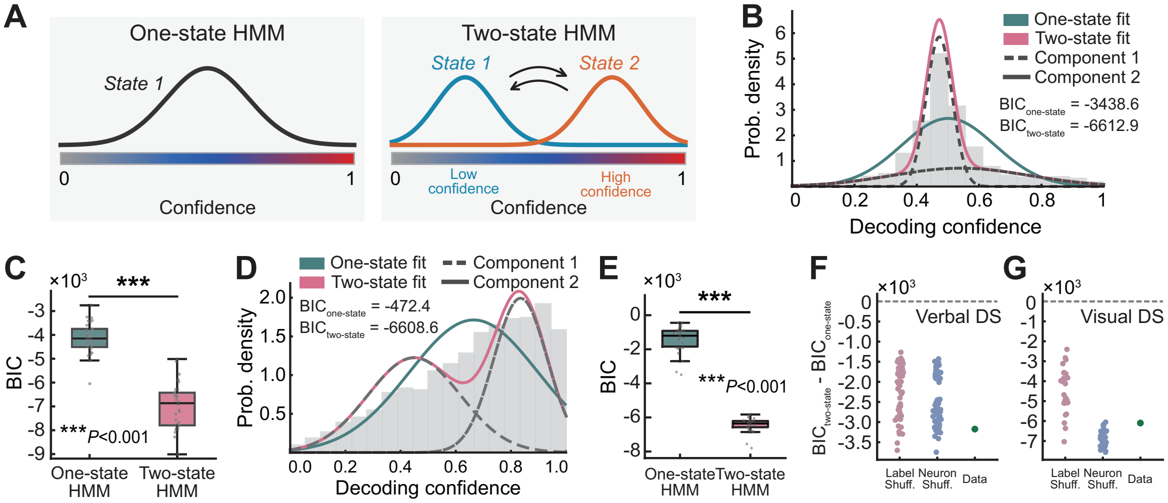



**Supplementary Fig. 3 |** One-state and two-state hidden Markov models of decoding confidence and their controls. (A) Schematic comparison of one-state and two-state hidden Markov models (HMMs) fitted to decoding confidence. The one-state model assumes a single confidence distribution, whereas the two-state model allows transitions between latent states characterized by lower and higher decoding confidence. (B) Distribution of decoding confidence during the maintenance period in the verbal WM dataset, with one-state and two-state HMM fits. Dashed curves show the two components of the two-state model. Bayesian information criterion (BIC) values are shown for the one- and two-state fits. Lower BIC indicates better model fit after accounting for model complexity. (C) Comparison of BIC between one-state and two-state HMMs across 30 resamples in the verbal WM dataset. For each resample, population decoding confidence was recomputed and fitted with one- and two-state HMMs. ***$P < 0.001$, one-sided Wilcoxon signed-rank test across resamples. (D,E) Same as (B) and (C) for the visual WM dataset (E: $P = 9.31 \times 10^{-10}$, one-sided Wilcoxon signed-rank test across resamples). (F) Difference in BIC between the two-state and the one-state model in the verbal WM dataset, for the real confidence map (green), for 60 maps in which the whole decoding was repeated with shuffled load labels (pink), and for 60 maps in which every neuron was assigned its own trial order within each set size (blue). Negative values favor the two-state model, which was preferred in all control maps. (G) Same as (F) for the visual WM dataset (30 maps of each kind).

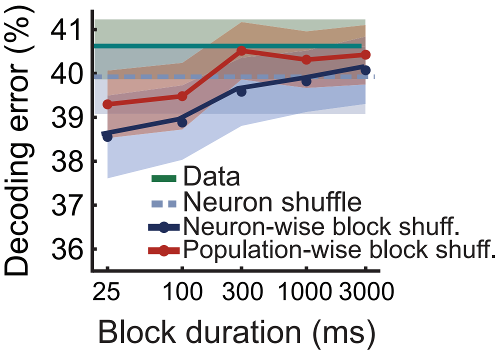


**Supplementary Fig. 4 |** Split-half shuffle analysis in the verbal WM dataset. Same as Fig. 6C for the verbal WM dataset, with segments of 25, 100, 300, 1,000 and 3,000 ms. Values are means over 20 random splits, and shading indicates ± s.e.m. across splits.

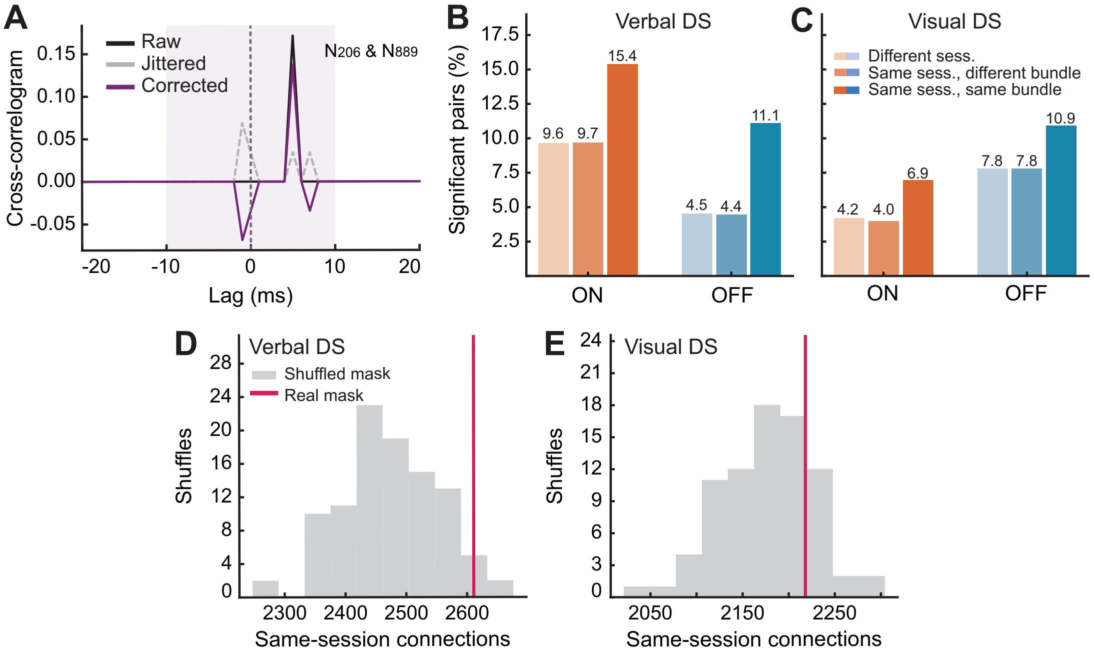



**Supplementary Fig. 5 |** Short-latency coupling between neurons in ON and OFF windows. (A) Example of a false positive. Cross-correlogram (CCG) of two neurons that were recorded in different sessions (N206 and N889), computed from the ON windows of the high-load trials in the verbal WM dataset (2.97 s of data). The second neuron fired a single spike in these windows, and its coincidence with a spike of the first neuron at a lag of 5 ms yields a peak in the corrected CCG that exceeds the significance criterion ($z = 24.3$). The black solid line indicates the raw CCG, the gray dashed line the PSTH-weighted jitter predictor, and the purple solid line the jitter-corrected CCG (raw minus jitter predictor). Shading marks lags within $\pm 10$ ms. (B,C) Percentage of testable pairs with a significant CCG peak ($z > 7$) in ON windows (orange) and OFF windows (blue) of the verbal (B) and visual (C) WM datasets, for pairs of neurons recorded in different sessions (light shade), for which any significant peak is a false positive, and for pairs recorded in the same session on different microwire bundles (medium shade) or on the same bundle (dark shade). Low- and high-load conditions are combined. (D,E) Number of pairs recorded in the same session with a significant CCG peak when each trial kept its own mask (red line) and when the mask was given to another trial of the same load (gray, 100 shuffles in D and 80 in E), for the ON mask in the verbal WM dataset (D, $P = 0.09$) and the OFF mask in the visual WM dataset (E, $P = 0.42$).

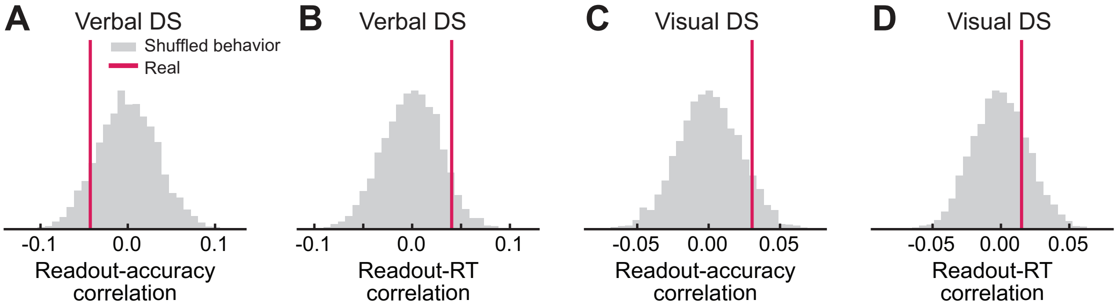


**Supplementary Fig. 6 |** The single-trial load read-out is not related to behavior. (A) Test of whether the load read-out of a session was larger on correct than on error trials in the verbal WM dataset. The statistic is the mean correlation between the read-out and the outcome of a trial within session and set size (red line), and the histogram shows the same statistic for 5,000 permutations of the outcome within session and set size. (B) Same as (A) for the relation between the read-out and the response time on correct trials, for which a negative correlation was expected. (C,D) Same as (A) and (B) for the visual WM dataset. One-sided $P$ values, without correction for multiple tests, were 0.89 (A), 0.93 (B), 0.088 (C) and 0.77 (D).

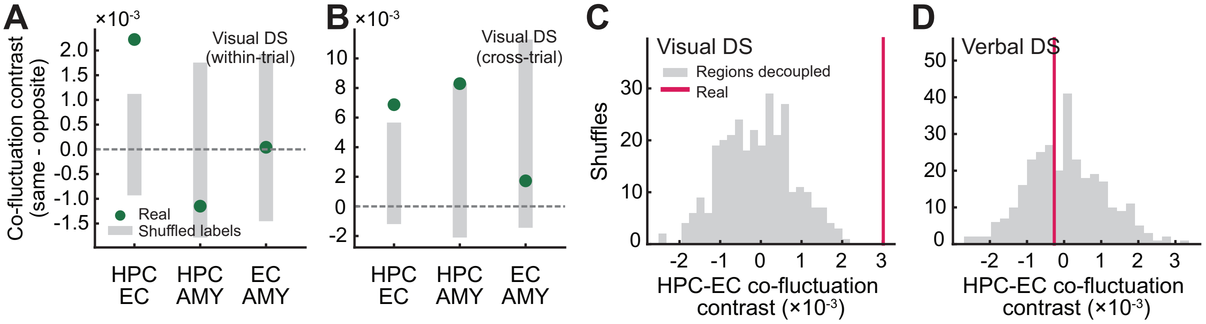



**Supplementary Fig. 7 |** Co-fluctuation of hippocampal and entorhinal neurons with the same load preference. (A) Co-fluctuation at 2 to 7 Hz within a trial in the visual WM dataset, for pairs of simultaneously recorded neurons in the hippocampus and entorhinal cortex (HPC-EC, 3,230 pairs in 7 sessions), in the hippocampus and amygdala (HPC-AMY, 1,439 pairs) and in the entorhinal cortex and amygdala (EC-AMY, 1,378 pairs). The statistic is positive when neurons with the same load preference fluctuate together more than neurons with opposite preferences (green circles). Gray bars show the 2.5th to 97.5th percentile of 300 repetitions with shuffled load labels. (B) Same as (A) for trial-to-trial fluctuations of the spike count in the maintenance period. (C) Second test for the HPC-EC pairs of the visual WM dataset. The statistic (red line) is compared with 300 repetitions in which the entorhinal neurons were assigned the trials of the same set size in a different order (gray). (D) Same as (C) for the verbal WM dataset, with all trials of each session (18 sessions with neurons in both regions).

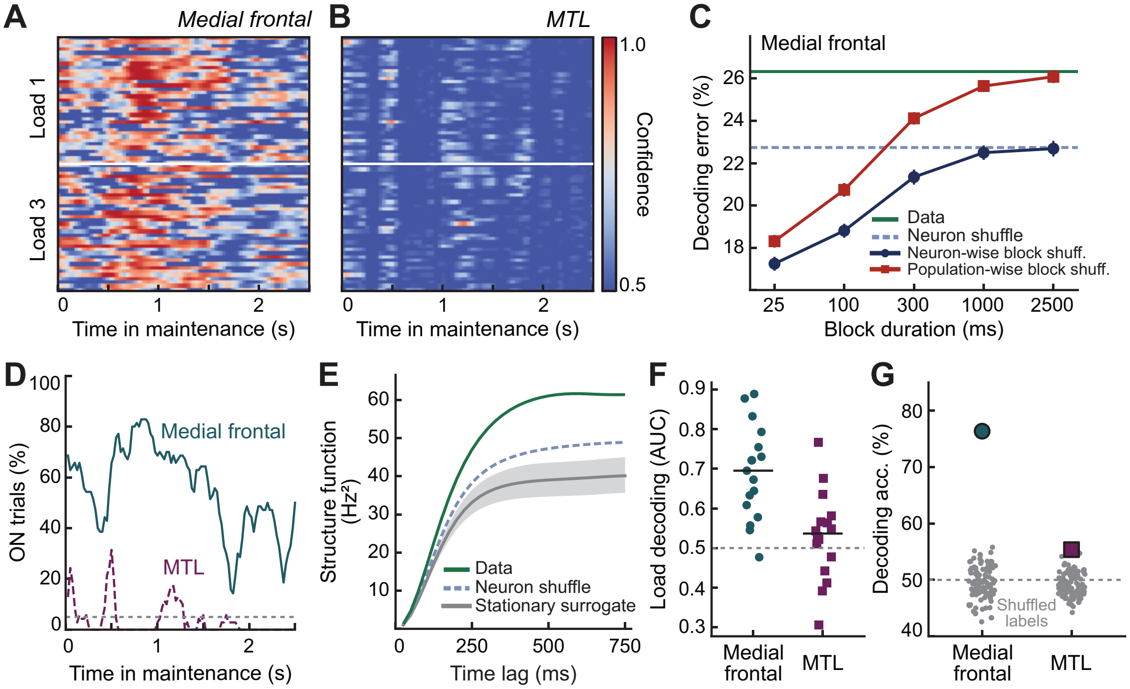


**Supplementary Fig. 8 |** Intermittent load read-out in a third dataset. (A) Trial-wise decoding confidence of the medial frontal population (389 neurons) during the maintenance period. Rows are pseudo-trials (35 with load 1 above the white line and 35 with load 3 below). Color shows the probability that a leave-one-out linear SVM assigned to the true load of the held-out trial, in 50-ms windows stepped by 25 ms. (B) Same as (A) for the MTL population (328 neurons). (C) Decoding error in the split-half shuffle analysis of the medial frontal population. Trial identities were permuted within each load in segments of the indicated duration (block duration), either independently for each neuron (filled circles) or jointly for all neurons (filled squares). Horizontal lines show the real data (green) and the data in which trial identities were permuted independently for each neuron (dashed). Data are mean $\pm$ s.e.m. over 32 random splits. (D) Percentage of trials that were ON ($P < 0.05$ against 100 decoders trained on shuffled labels) in each window, for the medial frontal population (solid line) and the MTL population (dashed line). The dotted line marks 5%. (E) Same as Fig. 3C for the medial frontal population (32 random splits). (F) Load read-out within single sessions on real trials (area under the ROC curve for load 3 against load 1), for sessions with at least five medial frontal neurons ($n = 17$) and sessions with at least five MTL neurons ($n = 16$). Black bars show the median and the dotted line marks chance. (G) Percentage of maintenance windows in which the held-out trial was assigned to the correct load, for the real labels (large symbols) and for 100 label shuffles (gray dots), computed on every fifth window. The dotted line marks 50%.

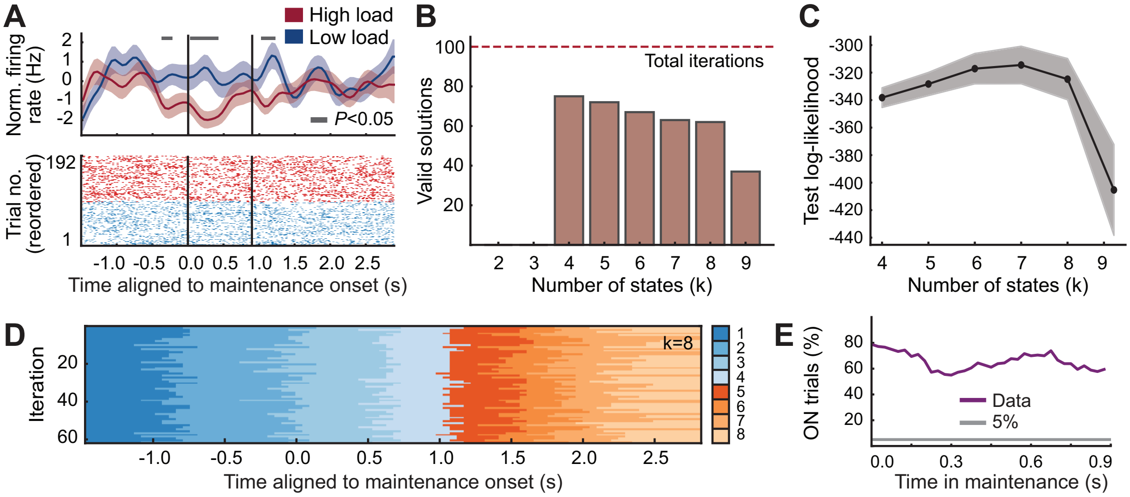


**Supplementary Fig. 9 |** Single-neuron load-dependent activity and data-driven segmentation of population dynamics during visual WM. (A) Peristimulus time histogram (PSTH, top) and spike raster (bottom) of an example hippocampal neuron for high- and low-load trials, aligned to maintenance onset. In the raster, trials are sorted by load. Gray bars indicate time bins with significant differences between loads (permutation test, $P < 0.05$). Vertical lines mark maintenance onset and retrieval onset. (B) Histogram of valid HMM solutions as a function of the number of hidden states ($k = 2$–$9$). The red dashed line indicates the total number of iterations (100). (C) Log-likelihood evaluated on the testing-half trajectory as a function of the number of hidden states ($k$) in the hidden Markov model (HMM). Points indicate mean log likelihood, and shading indicates $\pm$ s.e.m. across valid trial splits. (D) Same as Fig. 5E–H. Inferred HMM state sequences across repeated model fits for $k = 8$ latent states. Time is aligned to maintenance onset. (E) Percentage of pseudo-trials that were ON in each window of the maintenance period in the visual WM dataset. The gray line marks 5%.

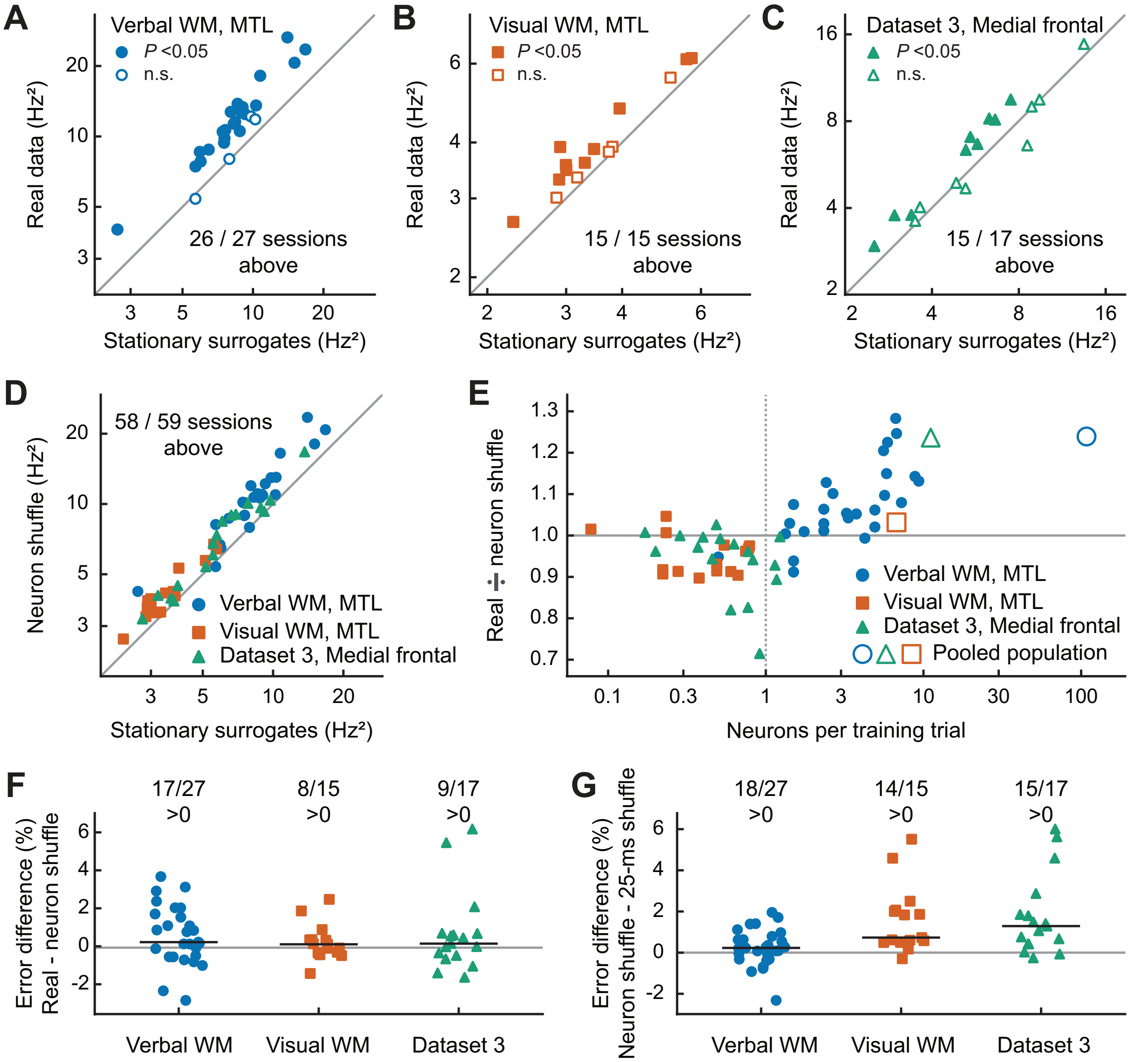


**Supplementary Fig. 10 |** Within-session validation of temporal fluctuation in WM coding. (A–C) Temporal variance of trial-wise decoding read-outs in real trials compared with stationary surrogates for verbal WM in MTL (A), visual WM in MTL (B), and dataset 3 in the medial frontal population (C). Each marker represents an individual recording session with at least five neurons. Real trials exhibited greater temporal variance than stationary surrogates in 26 of 27 sessions for verbal WM ($P = 2.2 \times 10^{-8}$), 15 of 15 sessions for visual WM ($P = 3.1 \times 10^{-5}$), and 15 of 17 sessions for medial frontal recordings ($P = 0.0055$, one-sided paired Wilcoxon signed-rank tests). Filled and open markers indicate significant ($P < 0.05$) and non-significant differences at the individual-session level, respectively. (D) Temporal variance following independent trial shuffling for each neuron compared with stationary surrogates. Greater temporal variance was observed in 58 of 59 sessions. (E) Ratio of temporal variance between real and neuron-wise shuffled trials as a function of the number of neurons per training trial (Spearman's $\rho = 0.64$, $P = 5.8 \times 10^{-8}$). Filled markers represent individual sessions, and open markers represent pooled populations. The horizontal line indicates equal temporal variance, and the vertical dashed line indicates an equal number of neurons and training trials. (F) Difference in decoding error between real and neuron-wise shuffled trials. Neuron-wise shuffling reduced decoding errors in 17 of 27 sessions for verbal WM ($P = 0.062$), 8 of 15 sessions for visual WM ($P = 0.599$), and 9 of 17 sessions for dataset 3 medial frontal recordings ($P = 0.487$). (G) Difference in decoding error between neuron-wise shuffled trials and trials shuffled independently across 25-ms segments for each neuron. Additional temporal shuffling reduced decoding errors in 18 of 27 sessions for verbal WM ($P = 0.111$), 14 of 15 sessions for visual WM ($P = 1.8 \times 10^{-4}$), and 15 of 17 sessions for medial frontal recordings ($P = 1.5 \times 10^{-4}$). In (F) and (G), horizontal black bars indicate medians, and $P$ values were obtained from two-sided paired Wilcoxon signed-rank tests.

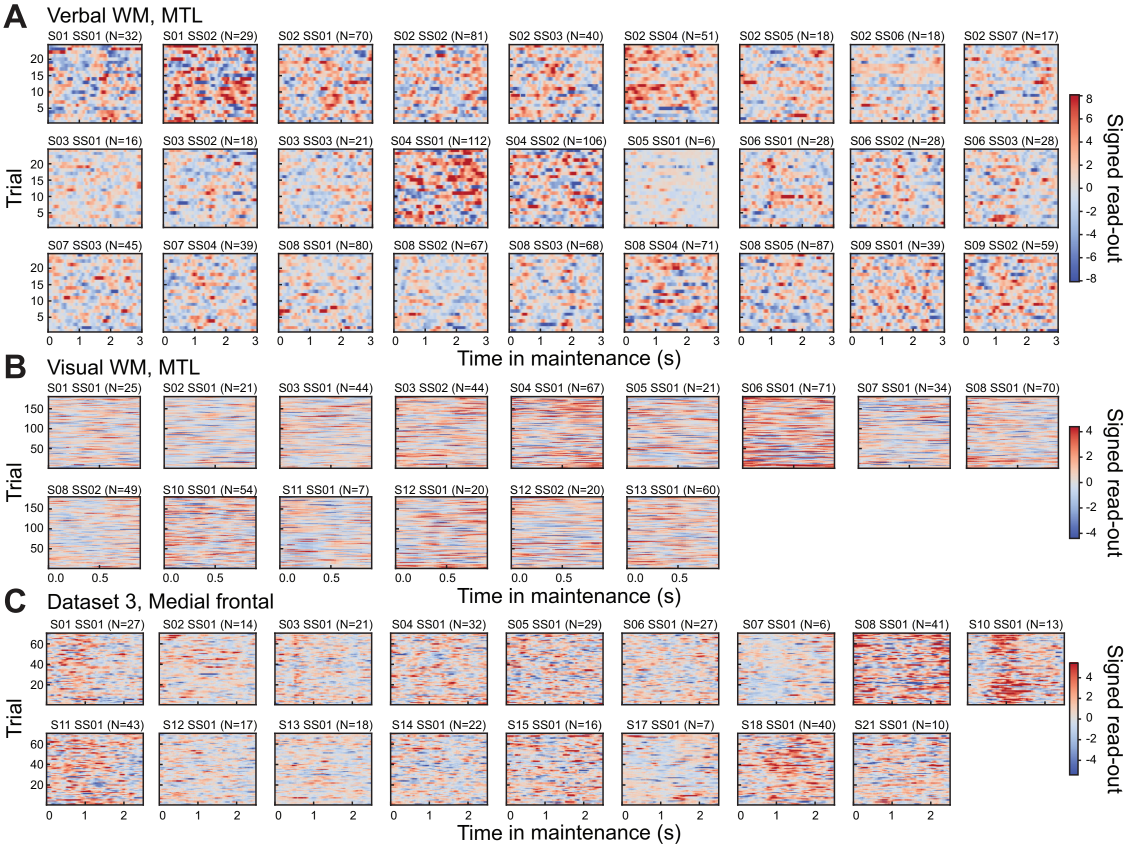


**Supplementary Fig. 11 |** Trial-wise decoding of memory load within individual recording sessions. (A–C) Time-resolved signed read-out during maintenance for individual recording sessions in the verbal WM (A), visual WM (B), and dataset 3 (C), corresponding to the sessions analyzed in Supplementary Fig. 10A–C. Each row represents an individual trial, and each column represents a 50-ms decoding window advanced in 25-ms steps. Signed read-out values were averaged across ten random split-half cross-validation runs. Positive (red) and negative (blue) values indicate read-out on the correct and incorrect sides of the decoding boundary. Color scales are shared across sessions within each dataset, with symmetric limits determined by the 98th percentile of absolute signed read-out values. S, Subject; SS, Session; N, number of neurons.

Table 1: Session-level trial and unit summary for the verbal WM dataset. The seven sessions that are listed with zeros contained local field potentials only, without single units, and were not analyzed.

| Session | Set size 4 | Set size 6 | Set size 8 | Included | Units recorded | Units recruited |
| --- | ---: | ---: | ---: | ---: | ---: | ---: |
| Subject 01 Session 01 | 21 | 12 | 17 | Yes | 37 | 32 |
| Subject 01 Session 02 | 24 | 11 | 15 | Yes | 31 | 29 |
| Subject 01 Session 03 | 0 | 0 | 0 | No | 0 | 0 |
| Subject 01 Session 04 | 0 | 0 | 0 | No | 0 | 0 |
| Subject 02 Session 01 | 17 | 17 | 15 | Yes | 71 | 70 |
| Subject 02 Session 02 | 17 | 15 | 15 | Yes | 82 | 81 |
| Subject 02 Session 03 | 22 | 9 | 19 | Yes | 41 | 40 |
| Subject 02 Session 04 | 19 | 14 | 15 | Yes | 51 | 51 |
| Subject 02 Session 05 | 20 | 15 | 11 | Yes | 18 | 18 |
| Subject 02 Session 06 | 23 | 13 | 14 | Yes | 18 | 18 |
| Subject 02 Session 07 | 19 | 14 | 16 | Yes | 18 | 17 |
| Subject 03 Session 01 | 19 | 18 | 10 | Yes | 16 | 16 |
| Subject 03 Session 02 | 21 | 15 | 14 | Yes | 20 | 18 |
| Subject 03 Session 03 | 13 | 15 | 22 | Yes | 23 | 21 |
| Subject 04 Session 01 | 20 | 17 | 12 | Yes | 139 | 112 |
| Subject 04 Session 02 | 17 | 17 | 16 | Yes | 136 | 106 |
| Subject 05 Session 01 | 18 | 15 | 17 | Yes | 6 | 6 |
| Subject 05 Session 02 | 17 | 19 | 14 | Yes | 4 | 3 |
| Subject 05 Session 03 | 22 | 15 | 13 | Yes | 1 | 1 |
| Subject 06 Session 01 | 23 | 16 | 11 | Yes | 37 | 28 |
| Subject 06 Session 02 | 17 | 12 | 21 | Yes | 40 | 28 |
| Subject 06 Session 03 | 21 | 12 | 16 | Yes | 39 | 28 |
| Subject 06 Session 04 | 0 | 0 | 0 | No | 0 | 0 |
| Subject 06 Session 05 | 0 | 0 | 0 | No | 0 | 0 |
| Subject 06 Session 06 | 0 | 0 | 0 | No | 0 | 0 |
| Subject 06 Session 07 | 0 | 0 | 0 | No | 0 | 0 |
| Subject 07 Session 01 | 0 | 0 | 0 | No | 0 | 0 |
| Subject 07 Session 02 | 10 | 15 | 23 | No | 85 | n/a |
| Subject 07 Session 03 | 17 | 21 | 12 | Yes | 58 | 45 |
| Subject 07 Session 04 | 21 | 13 | 16 | Yes | 48 | 39 |
| Subject 08 Session 01 | 21 | 13 | 16 | Yes | 85 | 80 |
| Subject 08 Session 02 | 21 | 14 | 15 | Yes | 69 | 67 |
| Subject 08 Session 03 | 23 | 11 | 16 | Yes | 69 | 68 |
| Subject 08 Session 04 | 18 | 12 | 20 | Yes | 76 | 71 |
| Subject 08 Session 05 | 22 | 19 | 8 | Yes | 87 | 87 |
| Subject 09 Session 01 | 16 | 18 | 14 | Yes | 60 | 59 |
| Subject 09 Session 02 | 14 | 16 | 19 | Yes | 61 | 59 |
| Total, included sessions | 563 | 428 | 439 | 29 | 1441 | 1298 |
| Total, all sessions | 573 | 443 | 462 | 29 of 37 | 1526 | 1298 |

Table 2: Session-level trial and unit summary for the visual WM dataset.

| Session | SS 1 | SS 2 | SS 4 | SS 6 | Included | Units recorded | Units recruited |
|---|---:|---:|---:|---:|---:|---:|---:|
| Subject 01 Session 01 | 47 | 47 | 47 | 48 | Yes | 33 | 25 |
| Subject 02 Session 01 | 48 | 48 | 48 | 48 | Yes | 36 | 21 |
| Subject 03 Session 01 | 48 | 48 | 48 | 48 | Yes | 52 | 44 |
| Subject 03 Session 02 | 48 | 48 | 48 | 47 | Yes | 54 | 44 |
| Subject 04 Session 01 | 48 | 47 | 48 | 48 | Yes | 85 | 67 |
| Subject 05 Session 01 | 48 | 48 | 48 | 48 | Yes | 29 | 21 |
| Subject 06 Session 01 | 48 | 48 | 48 | 48 | Yes | 96 | 71 |
| Subject 07 Session 01 | 48 | 48 | 48 | 45 | Yes | 48 | 34 |
| Subject 08 Session 01 | 47 | 48 | 48 | 47 | Yes | 87 | 70 |
| Subject 08 Session 02 | 48 | 48 | 47 | 48 | Yes | 63 | 49 |
| Subject 09 Session 01 | 41 | 45 | 43 | 45 | No | 21 | n/a |
| Subject 10 Session 01 | 47 | 47 | 47 | 47 | Yes | 62 | 54 |
| Subject 11 Session 01 | 48 | 48 | 48 | 48 | Yes | 11 | 7 |
| Subject 12 Session 01 | 48 | 48 | 47 | 48 | Yes | 29 | 20 |
| Subject 12 Session 02 | 48 | 48 | 48 | 48 | Yes | 28 | 20 |
| Subject 13 Session 01 | 48 | 48 | 48 | 48 | Yes | 73 | 60 |
| Total, included sessions | 717 | 717 | 716 | 714 | 15 | 786 | 607 |
| Total, all sessions | 758 | 762 | 759 | 759 | 15 of 16 | 807 | 607 |

Table 3: Session-level trial and unit summary for dataset 3 (Sternberg task with images).

| Session | Load 1 | Load 2 | Load 3 | Included | Units recorded | Units recruited | MTL recruited | Medial frontal recruited |
| --- | --- | --- | --- | --- | --- | --- | --- | --- |
| Subject 01 | 45 | 45 | 45 | Yes | 40 | 35 | 8 | 27 |
| Subject 02 | 45 | 45 | 45 | Yes | 32 | 30 | 16 | 14 |
| Subject 03 | 45 | 45 | 45 | Yes | 28 | 25 | 4 | 21 |
| Subject 04 | 45 | 45 | 45 | Yes | 76 | 64 | 32 | 32 |
| Subject 05 | 45 | 45 | 45 | Yes | 50 | 46 | 17 | 29 |
| Subject 06 | 36 | 36 | 36 | Yes | 35 | 28 | 1 | 27 |
| Subject 07 | 36 | 36 | 36 | Yes | 22 | 18 | 12 | 6 |
| Subject 08 | 36 | 36 | 36 | Yes | 74 | 65 | 24 | 41 |
| Subject 09 | 35 | 36 | 35 | Yes | 43 | 17 | 15 | 2 |
| Subject 10 | 45 | 45 | 45 | Yes | 28 | 21 | 8 | 13 |
| Subject 11 | 45 | 45 | 45 | Yes | 74 | 60 | 17 | 43 |
| Subject 12 | 45 | 45 | 45 | Yes | 22 | 21 | 4 | 17 |
| Subject 13 | 45 | 45 | 45 | Yes | 58 | 46 | 28 | 18 |
| Subject 14 | 45 | 45 | 45 | Yes | 65 | 54 | 32 | 22 |
| Subject 15 | 45 | 45 | 45 | Yes | 55 | 49 | 33 | 16 |
| Subject 16 | 36 | 36 | 36 | Yes | 33 | 19 | 19 | 0 |
| Subject 17 | 45 | 45 | 45 | Yes | 13 | 11 | 4 | 7 |
| Subject 18 | 45 | 45 | 45 | Yes | 118 | 77 | 37 | 40 |
| Subject 19 | 36 | 36 | 36 | Yes | 11 | 7 | 7 | 0 |
| Subject 20 | 45 | 45 | 45 | Yes | 5 | 5 | 1 | 4 |
| Subject 21 | 45 | 45 | 45 | Yes | 20 | 19 | 9 | 10 |
| Total | 890 | 891 | 890 | 21 of 21 | 902 | 717 | 328 | 389 |
